# PhosphoLink: a benchmarked AI-agent framework for evidence-traceable curation of kinase-substrate and phosphatase-substrate relationships

**DOI:** 10.64898/2026.12.09.772746

**Authors:** Yichuan Zhang, Bin Pang, Dong Xu, Duolin Wang

## Abstract

Protein phosphorylation and dephosphorylation are central mechanisms of cellular regulation mediated by kinases, phosphatases, and their substrates. However, experimentally supported kinase-substrate and phosphatase-substrate relationships remain dispersed across the literature, and existing resources provide incomplete and inconsistent coverage of these relationships and modification sites. Moreover, fully manual curation is difficult to sustain as the volume of published research continues to grow. Large language models offer a scalable approach to extracting information from biomedical literature, yet translating their outputs into trustworthy information remains challenging. We therefore developed a task-specific AI-agent framework to extract experimentally supported kinase-substrate phosphorylation and phosphatase-substrate dephosphorylation relationships from the biomedical literature, integrating evidence-controlled extraction, UniProt-based protein and modification-site normalization, and human-in-the-loop prompt optimization. Evaluations on held-out validation sets showed strong extraction performance, with recall of 80.99% and 85.85% and precision of 96.33% and 98.59% for kinase-substrate and phosphatase-substrate relationship extraction, respectively. On an independent test set of newly published literature, precision after confidence filtering was 91.0% and 92.9%, respectively. We further provide PhosphoLink (www.phospholink.org), a continuously updated, evidence-traceable resource with tools for flexible phosphorylation network exploration. It contains 34,628 kinase- and phosphatase-substrate relationships curated from 47,373 publications, with 11,643 (33.6%) absent from seven publicly available resources. Together, this work establishes a scalable and benchmarked framework for high-precision curation of phosphorylation signaling.

## 1 Introduction

Protein phosphorylation and dephosphorylation are central mechanisms of cellular regulation mediated by kinases, phosphatases, and their substrates [1, 2]. Although thousands of kinase-substrate and phosphatase-substrate (KS-PS) relationships have been experimentally documented, the supporting evidence is dispersed across a vast body of biomedical literature, making systematic retrieval, integration, and reuse difficult [3, 4]. Systematic literature curation is therefore essential for organizing these relationships into reusable regulatory knowledge.

Existing literature-curated resources, post-translational-modification knowledge bases, prediction-oriented resources, and pathway resources have made important contributions. PhosphoSitePlus [3] curates experimentally observed phosphorylation and other post-translational-modification sites; phospho.ELM [5] historically focused on curated phosphorylation sites, and DEPOD [4] focuses on phosphatases and their substrates. Prediction-oriented resources such as GPS 6.0 [6] and GPSD [7] organize experimentally supported kinase- or phosphatase-specific site information to support site prediction. iPTMnet [8] integrates curated resources with text-mined post-translational-modification relationships, dbPTM [9] aggregates experimentally supported sites and regulatory annotations, and KiNet [10] consolidates kinase-substrate interactions for network-level exploration. Broader signaling resources such as OmniPath [11] and SIGNOR [12] organize causal and pathway relationships, with OmniPath additionally integrating enzyme-post-translational modification interactions. These resources differ in biological scope, evidence granularity, source coverage, update history, protein-family representation, and site-annotation conventions. Many leave isoform-specific or site-level inconsistencies unresolved. In addition, existing resources often lack sufficient experimental evidence to determine relationship direction, evidence eligibility, and protein and modification-site assignments.

Addressing the inconsistencies in protein and modification-site annotations and the limited evidence traceability of existing resources requires overcoming various challenges. For example, proteins may be referred to by gene symbols, aliases, family-level names, or organism-specific nomenclature, creating ambiguities in protein identification across species [13, 14]. Modification sites may use non-reference residue numbering, correspond to particular isoforms, or be reported without sufficient sequence context, making consistent site-level annotation difficult. Another major challenge is distinguishing direct kinase- or phosphatase-mediated reactions from indirect changes in phosphorylation, pathway-level associations, and physical protein interactions. Because experimental evidence is often ambiguous or incomplete, manual interpretation can be subjective and lead to inconsistencies among curators. Even experienced curators may differ in how they apply curation criteria, potentially introducing curator-dependent bias and making curation difficult to reproduce across curators or repeated annotation efforts [15, 16]. In addition, the rapidly growing volume of biomedical literature makes exhaustive manual curation increasingly difficult to sustain.

To improve the scalability of literature curation, text-mining methods have long been used to identify relevant articles and extract biological information [17, 18]. General systems such as PubTator Central [19] provide large-scale recognition of genes, proteins, species, and other biomedical concepts, while phosphorylation-focused systems such as RLIMS-P [20] and MinePhos [21] extract kinases, substrates, phosphorylation events, and sites from the literature. Similarly, the BioCreative VI Kinome Curation Track evaluated text-mining systems for kinase-focused curation and showed that such systems can support corpus-scale literature triage [22]. However, conventional text-mining systems struggle to interpret the diverse, context-dependent language used to describe KS-PS relationships and their experimental evidence.

More recently, large language models (LLMs) have expanded biomedical information extraction by converting scientific text into structured outputs and extracting relations through natural-language instructions [23, 24]. Related studies have shown the value of explicit schemas, iterative human-guided refinement, and reproducible LLM-based extraction pipelines [25, 26]. For example, FuncFetch [27] combined literature screening with LLM-based extraction to retrieve the activities of plant metabolic enzyme families, although these activities involve small-molecule substrates rather than protein substrates and modification sites. However, model output alone does not establish a trustworthy curation process [26, 28]. When applied directly to KS-PS curation, LLMs may generate biologically plausible relationships that are not actually supported by the experimental evidence reported in the source publication [24]. They may also misinterpret the direction or nature of a relationship, confusing direct kinase or phosphatase activity with indirect phosphorylation changes, pathway-level associations, or non-catalytic protein interactions [24]. Even when the relationship itself is correctly identified, ambiguity in protein names, species, isoforms, and modification-site descriptions can lead to incorrect protein or site assignments [13], making additional normalization and evidence-based validation necessary. Reliable AI-assisted curation therefore requires explicit eligibility and exclusion rules, constrained output schemas, protein and site mapping, reviewable source evidence, and rigorous quality control and benchmarking [25, 26, 29]. AI agents can help operationalize these requirements by combining LLM capabilities with structured workflows, tool-assisted normalization, and evidence tracing. Prompt optimization provides one approach to systematically improving the LLM components of such agent systems. Recent prompt-optimization methods such as OPRO [30], ProTeGi [31], MIPRO [32], and TextGrad [33] show that LLM instructions can be systematically improved through model-generated feedback and search. In biological curation, these optimization strategies must additionally account for domain-specific evidence rules and curator oversight [26].

To address these limitations, we developed an AI agent with task-specific configurations to extract and normalize KS-PS relationships from the biomedical literature. The agent extracts evidence-supported KS-PS relationships under a shared evidence schema, preserves source passages and experimental context, maps protein identities and modification sites against UniProt [34], and integrates evidence from multiple publications while preserving links to the sources. To improve reliability, we used a human-in-the-loop prompt optimization strategy in which curator-guided error analysis iteratively refined extraction prompts before held-out validation evaluation. For each task, prompt optimization was restricted to the training set, and final prompt configurations were selected based on held-out validation set performance before large-scale deployment. Performance was further assessed on an independent test set of recent publications.

Literature-scale deployment of the AI agent produced PhosphoLink, the largest openly accessible, evidence-traceable database jointly covering KS-PS relationships. PhosphoLink contains 34,628 relationships curated from 47,373 publications, together with 47,700 reported modification sites and associated evidence information, and provides interactive tools for flexible phosphorylation network exploration. Together, this work establishes a scalable, benchmarked framework for high-precision curation and a comprehensive resource for exploring phosphorylation and dephosphorylation signaling relationships. PhosphoLink is freely accessible at https://www.phospholink.org/.

## 2 Methods

### 2.1 Overview of the PhosphoLink AI agent

We developed an AI agent to extract, normalize, and organize protein phosphorylation and dephosphorylation relationships from scientific literature. The workflow is summarized in Figure 1A-D. It centers on KS-PS relationship extraction followed by UniProt-based protein and modification-site normalization, producing evidence-traceable structured annotations linked to supporting literature. Phosphorylation and dephosphorylation were handled using the same overall processing steps and data format, with task-specific curation rules reflecting differences in how evidence is reported for the two reaction types.

**Figure 1.**
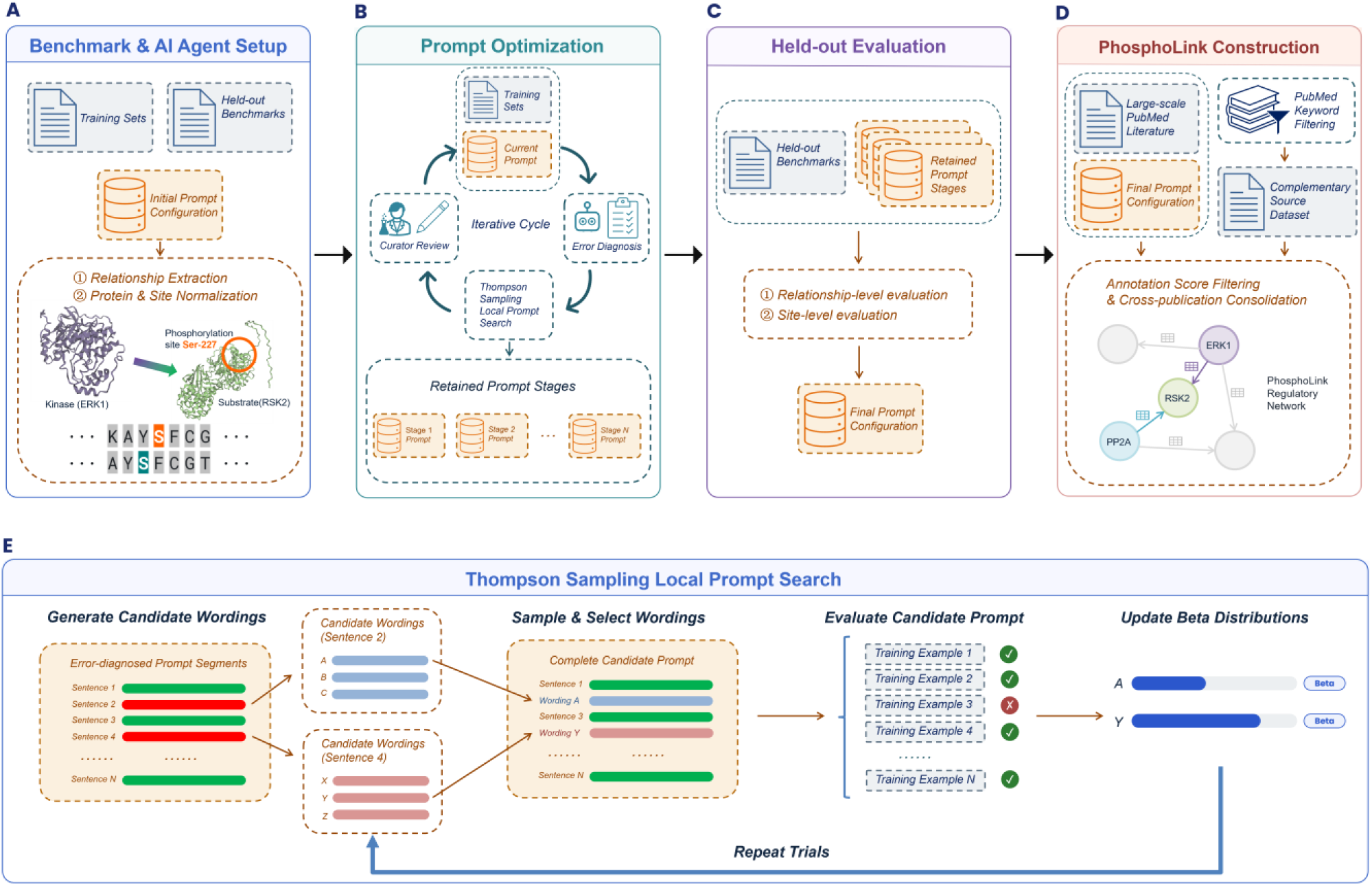
Overview of the PhosphoLink AI agent and human-in-the-loop prompt optimization. (A) Benchmark and AI agent setup. Task-specific training sets and held-out validation sets were established together with the initial prompt configuration and the relationship extraction and protein/site normalization framework. (B) Human-in-the-loop prompt optimization. Training-set errors were analyzed iteratively through error diagnosis, Thompson-sampling-guided local prompt search, and curator review, producing a series of retained prompt stages. (C) Held-out validation evaluation. After prompt optimization, retained prompt stages were evaluated on the held-out validation sets at the relationship and site levels, and the final prompt configuration was selected for deployment. (D) PhosphoLink construction. Large-scale PubMed literature was subjected to keyword filtering and processed using the final prompt configuration; the resulting annotations were combined with complementary source datasets and underwent Annotation Score filtering and cross-publication consolidation to construct the PhosphoLink regulatory network. (E) Thompson-sampling-guided local prompt search. Candidate wordings for error-diagnosed prompt segments were sampled in combinations and evaluated on training examples, with the beta distributions of selected candidates updated according to the resulting pass rates across repeated trials.

In brief, the workflow began with constructing task-specific training sets and held-out validation sets, along with relationship definitions, evidence criteria, and UniProt-based protein and site normalization rules. The training sets were used for error analysis and human-in-the-loop prompt optimization, including the Thompson-sampling-guided local prompt search shown in Figure 1E. After prompt optimization, the retained prompt versions were evaluated on the held-out validation sets using the same evaluation procedure, and the final prompt configuration was selected based on held-out validation performance and further assessed on an independent test set. The AI agent with the final prompt configuration was then applied to PubMed publications retained after keyword filtering, with the extracted relationships undergoing the same normalization, quality control, and cross-publication consolidation before integration with existing curated resources into PhosphoLink.

### 2.2 Training and benchmark datasets

For phosphorylation and dephosphorylation, the training sets were constructed based on reference relationships from GPS 5.0 [35] and DEPOD [4], respectively. To align these relationships with the curation rules used in this study, the corresponding PubMed publications were further reviewed, and the reference relationships were revised to reflect the enzyme, substrate, and modification evidence reported in the literature. The final phosphorylation training set contained 196 site-level records from 112 publications, whereas the dephosphorylation training set contained 93 relationships from 44 publications.

Separate from these two training sets, the held-out validation sets combined KS-PS relationships from multiple existing phosphorylation and dephosphorylation resources. Before evaluation, all relationships were organized using a consistent relationship representation and protein normalization procedure. The dephosphorylation held-out validation set contained 636 relationships from 438 publications, primarily derived from DEPOD [4], GPSD [7], and OmniPath [11]. The phosphorylation held-out validation set contained 1,841 relationships from 1,961 publications, primarily derived from KiNet [10], GPS 6.0 [6], and OmniPath [11]. No publication was shared between the training sets and the held-out validation sets, and the few relationships appearing in both a training set and its corresponding held-out validation set (29 for phosphorylation and 21 for dephosphorylation) were supported by different publications.

Separate from the training sets and held-out validation sets, an independent test set was constructed from publications from 2026 that played no role in prompt development, stage selection, or database construction. Unlike the training sets and held-out validation sets, in which every publication reported at least one reference relationship, this test set also included publications without eligible relationships. Candidate publications were retrieved from PubMed using the queries and keyword filters described in Supplementary Method S7, restricted to the PMC open-access subset. After excluding publications already included in PhosphoLink, 200 mammalian studies were randomly sampled for each reaction type. Reference annotations were manually curated according to the criteria described in Section 2.3, independently of the AI agent’s predictions, and relationships reported solely as background information were not included. The finalized annotations are provided in Supplementary Data S3E and S3F.

### 2.3 Relationship extraction and normalization

After establishing the training sets and held-out validation sets, we defined a common procedure for relationship extraction and normalization. PubMed publications were used as the primary text source for relationship extraction. As summarized in Figure 1A, relationship extraction and UniProt-based protein and site normalization were combined to produce evidence-traceable structured KS-PS relationship annotations linked to their supporting publications. Relationship extraction was performed using the OpenAI GPT-5 API (gpt-5-2025-08-07) without training or fine-tuning the underlying model. The key fields retained in these annotations are summarized in Supplementary Table S1. The same procedure was used for the training sets, held-out validation sets, and subsequent large-scale literature processing. Further details of the literature-processing workflow are given in Supplementary Methods S1-S3, and the prompt templates are provided in Supplementary Notes S1-S3.

A relationship was retained when the source publication reported experimental evidence linking a kinase or phosphatase to phosphorylation or dephosphorylation of a specific protein substrate. Eligible evidence included biochemical assays demonstrating the reaction and substrate-specific phosphorylation changes following enzyme perturbation, such as overexpression, knockdown, knockout, or inhibitor treatment. For phosphorylation, functional or mutational evidence linking a specific phosphosite to a named kinase or kinase family was also eligible. These criteria captured both direct enzymatic reactions and experimentally supported regulation of substrate phosphorylation. Pathway-level associations, protein co-occurrence, physical interactions alone, and relationships inferred solely from upstream or downstream signaling context were excluded. Inhibitor effects alone were insufficient unless accompanied by substrate-specific phosphorylation measurements or, for phosphorylation, functional evidence linking a defined phosphosite to the kinase. Reactions involving non-protein substrates, enzymes used solely as experimental reagents, and relationships explicitly contradicted by the reported findings were also excluded. When the evidence identified only an enzyme family, the relationship was retained at the family level.

To reduce inconsistencies in protein and modification-site annotations across the literature, we normalized both protein identities and modification-site positions. Using the protein names reported in the literature, the agent first retrieved candidate UniProt entries [34] and then selected the most appropriate entry based on the candidate information and publication context. Reported phosphorylation and dephosphorylation sites were normalized by mapping the amino acid type and residue number to the corresponding UniProt sequence. When the reported site did not match the canonical sequence, known isoform sequences were examined, and a short peptide surrounding a matched site was used to map its position back to the canonical sequence. If neither check succeeded, the nearest residue of the same amino-acid type within five positions of the reported number was used. Sites that could not be reliably mapped were retained as unresolved rather than assigned unsupported canonical positions. Together, these steps improved the consistency of protein and site annotations across publications, although ambiguities in protein identification and site mapping could not always be resolved. Detailed procedures for UniProt candidate retrieval, agent-based protein identification, and isoform-aware modification-site mapping are provided in Supplementary Methods S2-S3, with the protein identification prompts provided in Supplementary Note S2.

### 2.4 Human-in-the-loop prompt optimization using the training set

Prompt optimization was performed on the training sets using the human-in-the-loop workflow (Figure 1B). Prompt optimization focused on refining the wording of the curation instructions provided to the AI agent. The prompt encoded the curation instructions, including evidence eligibility, exclusion criteria, rules for special cases, and the required output structure. Its wording therefore affected which relationships were extracted and how the resulting annotations represented the extracted information. Prompt development and local search are detailed in Supplementary Method S4.

Prompt optimization for phosphorylation and dephosphorylation curation required domain judgment to determine whether proposed revisions were biologically appropriate and should be retained. Automated procedures therefore handled error diagnosis, candidate wording generation, and local search, while curator review remained the decision point for accepting, editing, or rejecting revisions. Revisions were limited to the relevant sentences or phrases rather than the entire prompt.

At the start of each optimization round, the AI agent with the current prompt ran on the training set, and its extraction outputs were compared with the corresponding reference relationships. For each identified discrepancy, a prompt diagnosis agent summarized possible causes based on the original publication, the AI agent output, the reference relationship, the scoring result, and the current prompt. Guided by this diagnosis, the system generated candidate wordings for the relevant prompt text and explored them through Thompson-sampling-guided local prompt search before curator review. Section 2.5 describes the local search procedure, and Figure 1E illustrates it. Each optimization step was recorded together with the corresponding discrepancy, diagnosis, target prompt text, candidate wording, extraction result, score, dataset, and model and evaluation settings, allowing its source and outcome to be traced.

A candidate identified through local search was incorporated into the complete prompt and re-evaluated on the entire training set as part of curator review. The curator then accepted, further edited, or rejected the revision based on whether it corrected the target error, whether it adversely affected previously correct examples, and whether it remained consistent with the intended curation rules. Prompt development was summarized using four retained stages (Stages 1-4). Site extraction was introduced as an explicit output requirement beginning with Stage 3; Stage 1 and Stage 2 did not produce site-level outputs. Training-set performance of these stages was summarized using the evaluation measures defined in Section 2.6 and is reported in Section 3.1. When further revisions no longer produced clear and consistent improvements on the training set and no additional changes were accepted, prompt optimization was concluded after Stage 4. All retained prompt stages were then evaluated on the held-out validation sets, with no further prompt revisions based on those results.

### 2.5 Thompson-sampling-guided local prompt search

When several plausible revisions were considered at one or more locations in the prompt, the number of possible combinations increased rapidly, making exhaustive evaluation impractical. Thompson sampling

[36] was therefore used to prioritize candidate combinations for testing, as illustrated in Figure 1E.

For each local prompt search, the targeted prompt text was divided into *S* sentence-level segments, and multiple candidate wordings, including the original wording, were considered for each segment. Thompson sampling was run for multiple trials to select candidate-wording combinations for evaluation. Let *s* denote a prompt segment, *k* a candidate within that segment, and *t* a search trial. Each candidate maintained a beta distribution, with parameters *α_s,k_*^(*t*)^ and *β_s,k_*^(*t*)^ representing the positive and negative feedback accumulated by that candidate before trial *t* . All candidates were initialized as Beta(1,1), indicating no initial preference for any wording. In trial *t* , a value was randomly sampled from the distribution of each candidate:

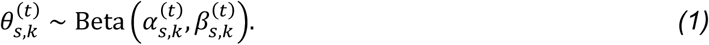

Here, *θ_s,k_*^(*t*)^ denotes the sampled value obtained by candidate *k* in segment *s* during trial *t*. For each prompt segment, the candidate with the highest sampled value was selected, and the selected candidates were combined into a complete candidate prompt. The resulting prompt was run on the relevant training examples and evaluated against the expected extraction results. Let *N* denote the total number of training examples evaluated in the trial, and *i* the *i*-th example. If the extraction result for example *i* met the expected result, *m_i_*^(*t*)^ = 1 ; otherwise, *m_i_*^(*t*)^ = 0 . An example met the expected result when the relationships extracted from its publication matched the reference annotation, that is, the same normalized KS-PS relationships without additional unsupported relationships and, from Stage 3 onward, the same reported sites. The trial pass rate was:

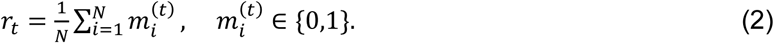

The trial pass rate *r_t_* was then used to update the beta distributions of the candidates selected in that trial:

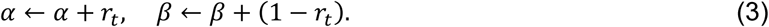

Higher pass rates contributed more positive feedback, whereas lower pass rates contributed more negative feedback; candidates not selected in a trial were not updated. Across trials, candidate wordings that had performed better became more likely to be selected, while alternative candidates continued to be explored. Thompson sampling was used only to identify promising local wording changes and did not determine whether a revision was accepted. Candidate revisions identified through the local search were submitted for the human-in-the-loop curator review described in Section 2.4.

### 2.6 Benchmark measures and statistical analysis

As summarized in Figure 1C, performance was evaluated using recall, precision, and F0.5 at the relationship and site levels. The same evaluation framework was used to summarize training-set performance during prompt development, held-out validation performance after prompt optimization, and performance on the independent test set. Benchmark construction and relationship matching are detailed in Supplementary Method S5.

For relationship-level evaluation, extracted and reference relationships were compared after protein normalization. Protein-level identities were represented by normalized UniProt accessions. An extracted relationship was considered a match when both the normalized enzyme and substrate accessions matched those of the corresponding reference relationship; family-level relationships were matched at the corresponding normalized family level. Recall was calculated as the proportion of reference relationships recovered by the AI agent (Equation 4), and precision as the proportion of all extracted relationships judged correct after reviewing their source publications (Equation 5).

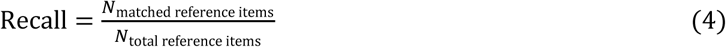

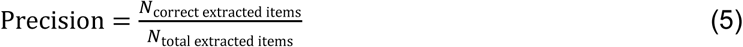

Here, an item denotes a KS-PS relationship for relationship-level evaluation and a modification site for site-level evaluation. For relationship-level evaluation, a matched reference item denotes a reference relationship recovered under the identity-matching rules above, whereas a correct extracted item denotes an extracted relationship judged to be supported by its source publication.

For site-level evaluation, a site was considered matched when the amino acid type was the same and the normalized position was within ±5 residues of the reference site. Site recall was calculated across all reference sites, and site precision across all extracted sites, using the definitions above. We additionally reported site recall among recovered relationships, restricted to reference sites whose corresponding KS-PS relationships were recovered.

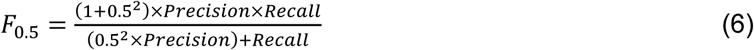

F0.5 was reported with greater weight given to precision than recall. Site recall among recovered relationships was reported separately and was not used to calculate site-level F0.5. Wilson 95% confidence intervals were calculated for recall and precision.

For the independent test set, the AI agent was applied using the same Stage 4 configuration as used for database construction, extracting relationships from abstracts and consulting full texts for site completion only when no site was reported in the abstract. AI agent relationships matching only statements reported solely as background information were counted as errors. Relationship- and site-level performance was evaluated both before and after applying the Annotation Score threshold of 3.5 used during database construction (Section 2.7). This evaluation assessed performance within the selected population of recent, keyword-matched, open-access mammalian literature.

### 2.7 Large-scale extraction and PhosphoLink construction

Figure 1D summarizes the workflow for large-scale extraction and PhosphoLink construction. For AI-agent-based literature curation, PubMed publications were first subjected to keyword filtering. The filtering targeted literature describing phosphorylation or dephosphorylation relationships by combining kinase- or phosphatase-related terms with terms related to substrates, regulatory interactions, and modification sites. The complete search queries are provided in Supplementary Table S2. After this step, the finalized AI agent was applied to the retained publications. Each normalized relationship annotation received two LLM-generated confidence scores on a 0-1 scale: relationship-extraction confidence and protein-normalization confidence. The two confidence scores were multiplied to obtain a combined confidence score, which was globally min-max normalized to a 0-1 scale and then linearly transformed to a 1-5 Annotation Score. PhosphoLink combined agent-derived relationships with relationships from seven resources: DEPOD [4], GPS 6.0 [6], GPSD [7], OmniPath [11], iPTMnet [8], KiNet [10], and SIGNOR [12].

PhosphoSitePlus [3] was not included because its datasets are no longer openly available for download. Agent-derived relationships and sites not represented in any of these resources were designated agent-only records. Database integration and Annotation Score calculation are described further in Supplementary Method S6.

To evaluate the association between Annotation Score and relationship accuracy, we compared the scores with accuracy labels from the held-out validation set precision evaluation using ROC AUC and a Bayesian logistic model. An Annotation Score threshold of 3.5 was predefined for retaining annotations during large-scale database construction. Its suitability was subsequently assessed using the held-out validation set precision evaluation by examining the association between Annotation Score and relationship accuracy.

Retained annotations were grouped by normalized enzyme, substrate, and reaction type. Annotations from different publications describing the same normalized relationship were consolidated into a single KS-PS relationship. In contrast, publication-specific evidence, including the PMID, supporting passage, experimental context, original site, and normalized site, was preserved separately. Accordingly, multiple publications could support a single relationship. Reaction-specific relationship counts distinguished phosphorylation from dephosphorylation, whereas the overall resource total counted unique normalized KS-PS pairs across both reaction types. Publication count was defined as the number of distinct PubMed publications supporting at least one retained relationship.

After cross-publication consolidation, each unique KS-PS relationship supported by retained agent-derived annotations was assigned a Relationship Evidence Score for relationship-level ranking and review prioritization. The Annotation Score and Relationship Evidence Score served different purposes: the Annotation Score determined which individual annotations were retained before consolidation, whereas the Relationship Evidence Score ranked consolidated relationships afterward and did not affect annotation retention. Let *q* denote the mean 0-1 combined confidence value underlying the Annotation Scores over the distinct PMIDs supporting the relationship (one value per PMID), and *n* the number of distinct PMIDs supporting the relationship. Evidence from integrated external resources carries no Annotation Score and contributes to neither term. The contribution from publication count was represented by a bounded function with diminishing incremental contribution as the number of supporting publications increased:

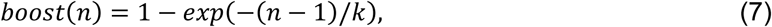

and the Relationship Evidence Score was

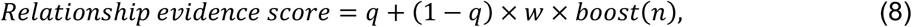

where *k* = 2 and *w* = 0.4. This design combines the average confidence across the supporting PMIDs with the number of distinct supporting publications while limiting the contribution from publication count. The resulting score remains within the same 0-1 range and was displayed on the same 1-5 scale as the Annotation Score.

## 3 Results

### 3.1 Prompt optimization yields high-precision relationship extraction on held-out validation sets

Human-in-the-loop prompt optimization produced four major prompt stages. Across these stages, the prompts were refined to include clearer evidence criteria, exclusion rules, and extraction instructions. Site extraction was introduced beginning in Stage 3. Table 1 summarizes performance across prompt stages, along with held-out validation set performance for the final prompt configuration. Overall, prompt optimization improved relationship-level performance relative to the initial prompt and site-level performance after introducing site extraction. After Stage 4, further revisions did not produce clear, consistent improvements on the training set, so prompt development concluded. The retained prompt stages were then evaluated on the held-out validation sets, where Stage 4 achieved the highest F0.5 for both reaction types and was selected as the final configuration for large-scale deployment. The held-out results for earlier prompt stages are provided in Supplementary Table S3. To assess whether the relationship-level overlap between the training sets and held-out validation sets (Section 2.2) influenced the held-out results, recall was recalculated after excluding the overlapping relationships. Recall remained essentially unchanged for both phosphorylation (81.07% versus 80.99%) and dephosphorylation (85.69% versus 85.85%), suggesting that held-out performance was not attributable to relationships represented in the training sets.

**Table 1.** Performance of prompt stages on training sets and the held-out validation set.

|  |  | **Relationship-level performance** |  |  | **Site-level performance** |  |  |  |
| **Reaction type** | **Stage** | **Recall % [95% CI]** | **Precision % [95% CI]** | **F0.5 %** | **Site recall<sup>1</sup> % [95% CI]** | **Site recall<sup>2</sup> % [95% CI]** | **Precision % [95% CI]** | **F0.5** |
|---|---|---|---|---|---|---|---|---|
| Training-set performance |  |  |  |  |  |  |  |  |
| Phosphorylation | 1 | 71.94 [65.27, 77.76] | 100.00 [96.60, 100.00] | 92.76 | - | - | - | - |
| Phosphorylation | 2 | 95.41 [91.50, 97.57] | 93.02 [88.81, 95.73] | 93.49 | - | - | - | - |
| Phosphorylation | 3 | 95.92 [92.15, 97.92] | 97.01 [93.18, 98.71] | 96.79 | 86.73 [81.27, 90.78] | 90.43 [85.37, 93.86] | 52.62 [47.84, 57.35] | 57.11 |
| Phosphorylation | 4 | 88.78 [83.59, 92.47] | 98.09 [94.53, 99.35] | 96.07 | 79.59 [73.41, 84.64] | 89.66 [84.24, 93.36] | 53.17 [48.14, 58.15] | 56.96 |
| Dephosphorylation | 1 | 53.76 [43.68, 63.55] | 100.00 [91.03, 100.00] | 85.32 | - | - | - | - |
| Dephosphorylation | 2 | 86.02 [77.54, 91.65] | 98.81 [93.56, 99.79] | 95.96 | - | - | - | - |
| Dephosphorylation | 3 | 81.72 [72.66, 88.26] | 100.00 [94.50, 100.00] | 95.72 | 27.14 [20.46, 35.05] | 30.89 [23.41, 39.53] | 79.17 [65.74, 88.27] | 57.23 |
| Dephosphorylation | 4 | 81.72 [72.66, 88.26] | 100.00 [94.50, 100.00] | 95.72 | 27.14 [20.46, 35.05] | 30.89 [23.41, 39.53] | 79.17 [65.74, 88.27] | 57.23 |
| Held-out validation performance |  |  |  |  |  |  |  |  |
| Phosphorylation | 4 | 80.99 [79.13, 82.72] | 96.33 [95.30, 97.14] | 92.81 | 64.19 [62.51, 65.84] | 79.39 [77.78, 80.91] | 89.88 [88.62, 91.02] | 83.22 |
| Dephosphorylation | 4 | 85.85 [82.92, 88.34] | 98.59 [97.12, 99.31] | 95.75 | 71.99 [66.48, 76.90] | 84.23 [79.10, 88.29] | 87.82 [83.05, 91.38] | 84.12 |

Site-level metrics are shown only for Stages 3 and 4, because site extraction was introduced in Stage 3. Wilson 95% confidence intervals are shown for recall and precision Site-level F0.5 is calculated from site recall and site precision; site recall among recovered relationships is reported separately. <sup>1</sup>Recall across all reference sites. <sup>2</sup>Recall restricted to sites linked to recovered relationships. Dephosphorylation results were identical between Stage 3 and Stage 4 on the training set but differed on the held-out validation set (Supplementary Table S3).

### 3.2 Literature-scale curation produces an evidence-traceable PhosphoLink resource

After Annotation Score filtering and cross-publication consolidation, the AI agent contributed 19,885 KS-PS relationships from 32,559 PubMed publications published through 2025. These agent-derived records were integrated with the seven existing resources. The resulting PhosphoLink resource, supported by 47,373 publications, contained 29,696 phosphorylation relationships with 42,083 sites and 4,935 dephosphorylation relationships with 5,617 sites. The six downloadable PhosphoLink datasets are described in Supplementary Data S1A-S1F. Source coverage for PhosphoLink relationships and sites is summarized in Table 2. Agent-only records contributed substantially to this coverage. They accounted for 11,643 relationships (33.6%) and 7,309 sites (15.3%) that were not represented in any of the seven existing resources. Most agent-only additions were phosphorylation records, although dephosphorylation records also added 1,603 relationships and 788 reported sites beyond these resources. Agent-only records also showed high reliability in an independent manual audit of 200 relationships (100 phosphorylation, 100 dephosphorylation). Relationship accuracy was 93% for phosphorylation and 97% for dephosphorylation, indicating that agent-only records expanded coverage while maintaining high reliability.

**Table 2.**
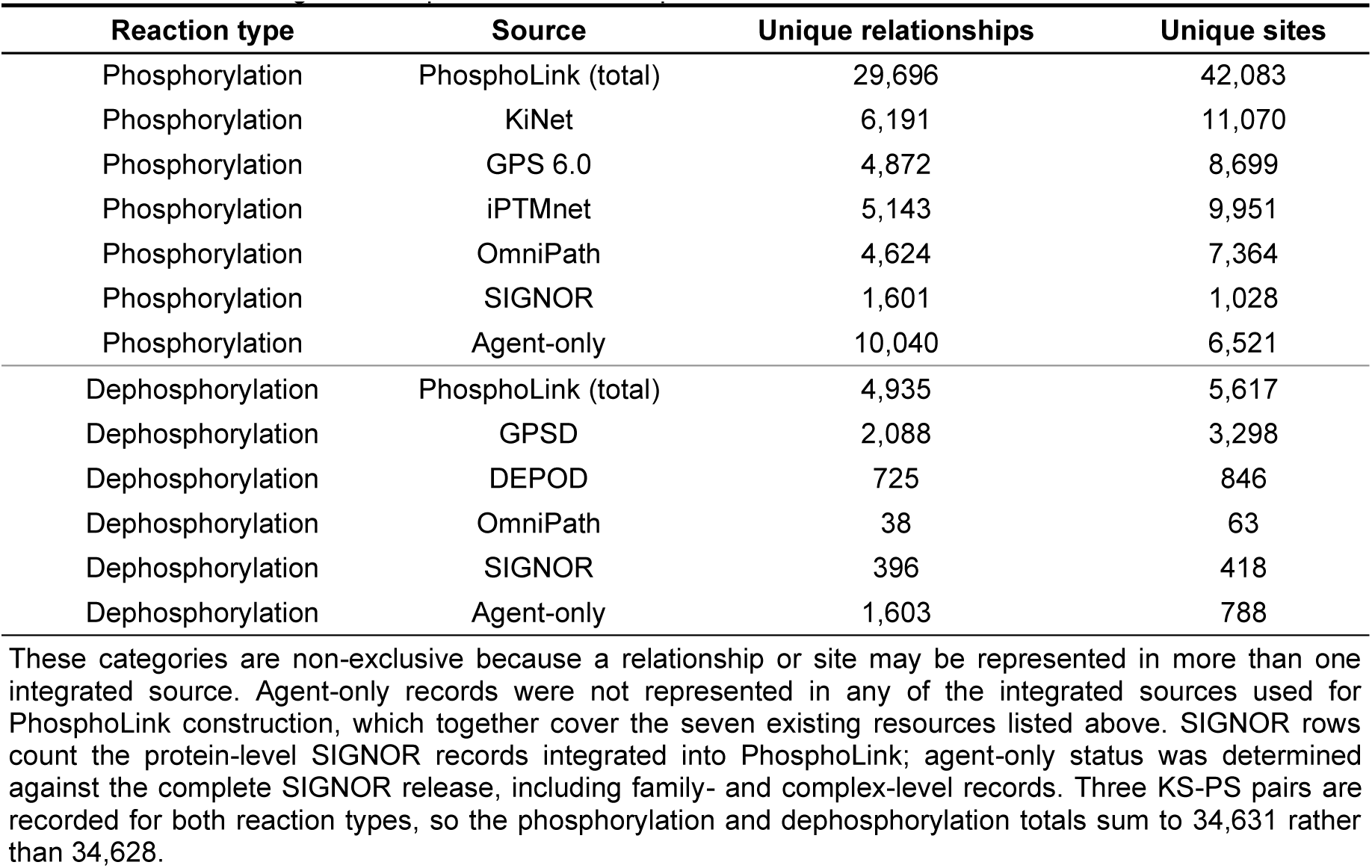
Source coverage of PhosphoLink relationships and sites.

We further examined how the agent-derived relationships and sites were distributed by publication year and what proportion of each year’s additions was agent-only. Phosphorylation accounted for most yearly additions, while smaller numbers of dephosphorylation additions were consistently observed. The agent-only proportion generally increased with publication year, from 37% of relationships and 35% of sites in publications through 2010 to 89% and 87%, respectively, in 2025 (Figure 2 and Supplementary Table S4).

**Figure 2.**
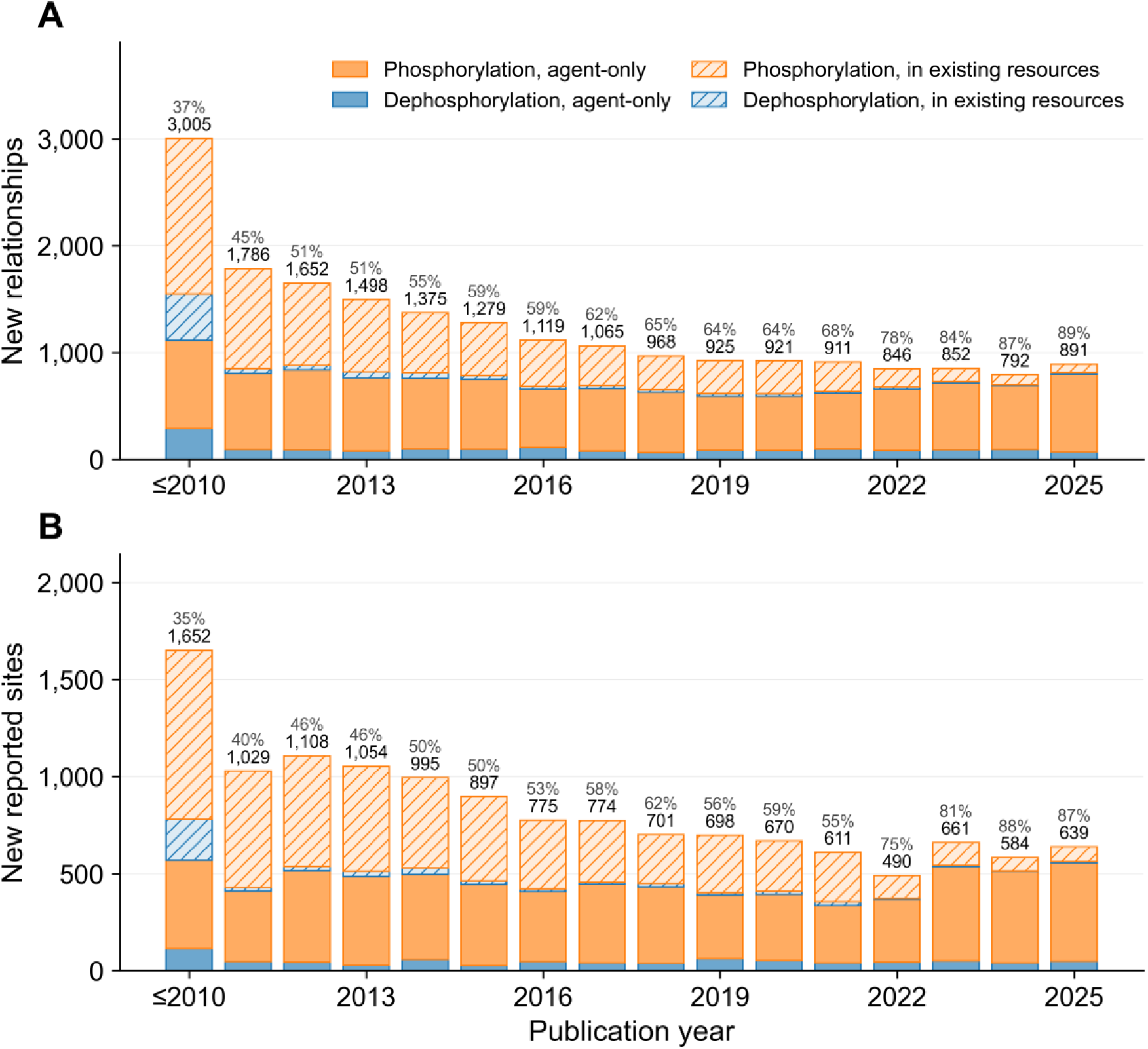
Yearly additions of agent-derived relationships and sites by publication year through 2025. (A) New unique KS-PS relationships by year group. (B) New reported modification sites by year group. Solid segments show agent-only records not represented in any of the seven existing resources; hatched segments show records already represented in at least one of these resources. Colors indicate phosphorylation and dephosphorylation, and the numbers above each bar give the yearly total and the agent-only percentage. Detailed cumulative yearly counts are provided in Supplementary Table S4.

### 3.3 Annotation Score is associated with relationship accuracy

Because the Annotation Score was used to filter records during PhosphoLink construction, we examined its association with relationship accuracy in the held-out validation set. Among 2,131 evaluated relationship instances, 2,064 were judged correct and 67 incorrect (overall accuracy, 96.9%). Correct records had higher mean Annotation Scores than incorrect records for both phosphorylation (4.25 vs. 3.08) and dephosphorylation (4.31 vs. 3.25) (Figure 3A).

**Figure 3.**
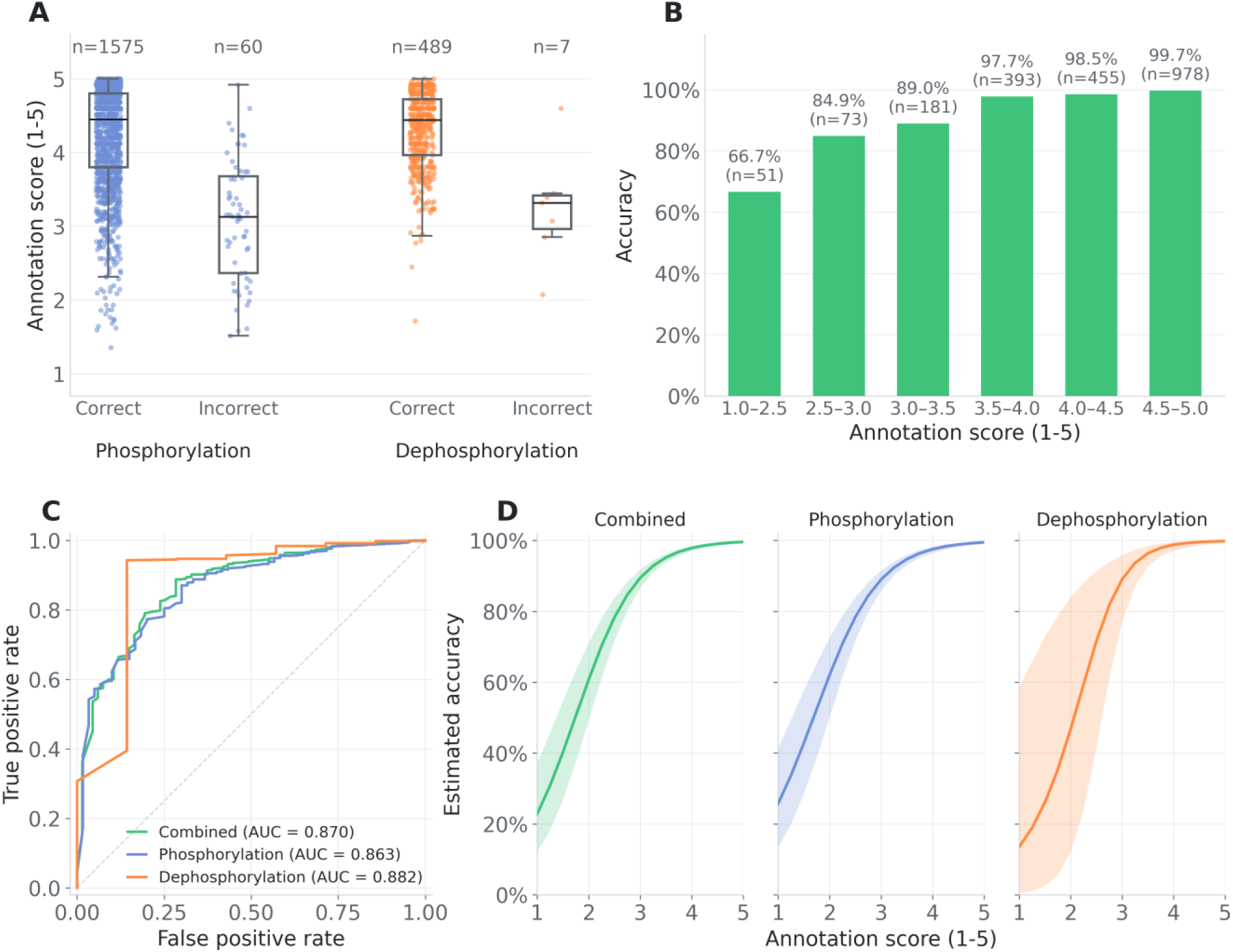
Annotation Score is associated with relationship accuracy in the held-out validation set. (A) Score distributions for correct and incorrect phosphorylation and dephosphorylation extraction instances. (B) Pooled accuracy across Annotation Score bins, with the number of reviewed instances shown for each bin. (C) ROC curves for combined, phosphorylation, and dephosphorylation records. (D) Bayesian logistic estimates of accuracy as a function of Annotation Score for combined, phosphorylation, and dephosphorylation records; shaded regions indicate 95% credible intervals.

Accuracy increased across Annotation Score bins (Figure 3B), from 66.7% for scores of 1.0-2.5 to 97.7%-99.7% for scores above 3.5. These results support using 3.5 as the operational retention threshold for large-scale construction.

ROC analysis further showed that Annotation Score discriminated between correct and incorrect records, with an overall AUC of 0.870 (95% CI, 0.822-0.911). AUCs were 0.863 and 0.882 for phosphorylation and dephosphorylation, respectively (Figure 3C). Bayesian logistic regression also showed a positive association between Annotation Score and record accuracy (Figure 3D). Thus, the Annotation Score supports ranking and filtering records, while the observed accuracy by score range provides an empirical guide to interpretation.

### 3.4 Manual evaluation of PhosphoLink production records

To assess the quality of agent-derived PhosphoLink production records, we evaluated phosphorylation and dephosphorylation records across three Relationship Evidence Score ranges: 3.5-4.0, 4.0-4.5, and 4.5-5.0. For each combination of reaction type and Relationship Evidence Score range, 100 production records were randomly sampled, yielding 600 records for manual evaluation (Table 3). All sampled records came from relationships supported by at least one retained agent-derived annotation. Integrated external resources also supported some of these relationships, and their external sites were evaluated together with the agent-derived sites (Supplementary Table S6); relationships supported only by external resources were not sampled. Each sampled record was reviewed against its supporting publication to assess relationship accuracy, evidence traceability, and site accuracy. Relationship accuracy was assessed for the normalized KS-PS relationship represented by each record. Evidence traceability was considered correct when (i) the PMID, publication, and evidence record identified the actual source publication; (ii) the stored evidence text, reported site, mapped site, and source fields were consistent with that publication; (iii) the evidence record contained enough information to explain why the relationship was included in PhosphoLink; and (iv) the evidence was not assigned to a different enzyme, substrate, reaction type, or site. Site accuracy was calculated across all displayed sites. We also calculated site accuracy using only sites from correct relationships.

**Table 3.** Manual evaluation of PhosphoLink production records across Relationship Evidence Score ranges.

|  |  | **Relationship-level performance** |  | **Site-level performance** |  |
| **Reaction type** | **Score** | **Relationship accuracy<br>[95% CI]** | **Evidence traceability<br>[95% CI]** | **Site accuracy<sup>1</sup><br>[95% CI]** | **Site accuracy<sup>2</sup><br>[95% CI]** |
|---|---|---|---|---|---|
| Phosphorylation | 3.5-4.0 | 81%<br>[72.22%, 87.49%] | 94%<br>[87.52%, 97.22%] | 64.10%<br>[53.03%, 73.85%] | 76.92%<br>[65.36%, 85.49%] |
| Phosphorylation | 4.0-4.5 | 94%<br>[87.52%, 97.22%] | 97%<br>[91.55%, 98.97%] | 63.79%<br>[54.74%, 71.97%] | 66.07%<br>[56.90%, 74.18%] |
| Phosphorylation | 4.5-5.0 | 99%<br>[94.55%, 99.82%] | 100%<br>[96.30%, 100%] | 93.40%<br>[86.99%, 96.76%] | 95.19%<br>[89.24%, 97.93%] |
| Dephosphorylation | 3.5-4.0 | 82%<br>[73.33%, 88.30%] | 96%<br>[90.16%, 98.43%] | 87.04%<br>[75.58%, 93.58%] | 94%<br>[83.78%, 97.94%] |
| Dephosphorylation | 4.0-4.5 | 89%<br>[81.37%, 93.75%] | 97%<br>[91.55%, 98.97%] | 73.68%<br>[62.82%, 82.27%] | 77.78%<br>[66.91%, 85.83%] |
| Dephosphorylation | 4.5-5.0 | 93%<br>[86.25%, 96.57%] | 98%<br>[93%, 99.45%] | 81.73%<br>[73.22%, 87.98%] | 88.54%<br>[80.64%, 93.48%] |

Wilson 95% confidence intervals are shown. <sup>1</sup>Site accuracy was calculated across all displayed sites. <sup>2</sup>Site accuracy among correct relationships was restricted to displayed sites belonging to correct relationships.

Relationship accuracy ranged from 81% to 99% across the six groups and increased with Relationship Evidence Score range for both reaction types. For phosphorylation records, relationship accuracy increased from 81% in the 3.5-4.0 range to 94% in the 4.0-4.5 range and 99% in the 4.5-5.0 range. For dephosphorylation records, the corresponding accuracy rates increased from 82% to 89% and 93%. Evidence traceability remained between 94% and 100% across all groups, indicating that the large majority of final records could be traced to the corresponding literature evidence.

Weighted by the number of score-bearing relationships in each Relationship Evidence Score range of the current release, the overall relationship accuracy was 92.9% for phosphorylation and 88.0% for dephosphorylation. Both the Annotation Score and the Relationship Evidence Score are displayed on the PhosphoLink website. The production-record accuracy estimates across Relationship Evidence Score ranges reported here, together with the held-out validation set accuracy estimates across Annotation Score ranges (Figure 3B), provide users with empirical guidance for interpreting each score.

Overall site accuracy ranged from 63.79% to 93.40% across the six groups, while site accuracy among correct relationships ranged from 66.07% to 95.19%. For phosphorylation records, overall site accuracy was 64.10%, 63.79%, and 93.40% across the three score ranges, with corresponding values among correct relationships of 76.92%, 66.07%, and 95.19%. For dephosphorylation records, overall site accuracy was 87.04%, 73.68%, and 81.73%, with corresponding values among correct relationships of 94.00%, 77.78%, and 88.54%. Neither site measure showed a consistent monotonic change with increasing Relationship Evidence Score range. This pattern reflects the design of the Relationship Evidence Score, which combines the mean per-publication extraction confidence with a bounded, diminishing-return contribution from the number of supporting publications, but does not directly assess site-mapping accuracy. Consistent with this, site accuracy differed substantially by whether canonical-position assignment required correction: sites with a direct canonical match were correct in 97.42% of cases, compared with 70.00% for sites requiring isoform-aware or residue-search correction (Supplementary Table S6). Supplementary Table S5 reports protein normalization accuracy across the same score-stratified sample.

### 3.5 Performance of the AI agent on an independent test set

We applied the frozen Stage 4 configuration to an independent test set of 400 publications from 2026 (Section 2.2). Of the 200 phosphorylation and 200 dephosphorylation publications, 109 and 68 reported at least one eligible relationship (128 and 82 reference relationships), whereas the remaining 91 and 132 reported none and were used to assess extractions from publications without an eligible relationship (Table 4).

**Table 4.** Performance of the frozen AI agent on the independent test set.

|  |  | **Relationship-level performance** |  |  | **Site-level performance** |  |  |  |
| **Reaction type** | **Annotation Score** | **Recall % [95% CI]** | **Precision % [95% CI]** | **F0.5 %** | **Site recall<sup>1</sup> % [95% CI]** | **Site recall<sup>2</sup> % [95% CI]** | **Precision % [95% CI]** | **F0.5** |
|---|---|---|---|---|---|---|---|---|
| Phosphorylation | All | 89.06<br>[82.48, 93.37] | 85.61<br>[78.61, 90.59] | 86.28 | 73.18<br>[66.97, 78.60] | 86.56<br>[80.91, 90.73] | 99.37<br>[96.50, 99.89] | 92.73 |
| Phosphorylation | ≥3.5 | 80.47<br>[72.76, 86.41] | 90.99<br>[84.21, 95.03] | 88.67 | 67.27<br>[60.82, 73.13] | 87.06<br>[81.18, 91.30] | 99.31<br>[96.20, 99.88] | 90.67 |
| Dephosphorylation | All | 89.02<br>[80.44, 94.12] | 90.24<br>[81.91, 94.97] | 90.00 | 79.75<br>[69.60, 87.13] | 95.45<br>[87.47, 98.44] | 91.18<br>[82.06, 95.89] | 88.64 |
| Dephosphorylation | ≥3.5 | 78.05<br>[67.95, 85.64] | 92.86<br>[84.34, 96.91] | 89.46 | 73.42<br>[62.76, 81.91] | 95.08<br>[86.51, 98.31] | 90.48<br>[80.74, 95.56] | 86.46 |

AI agent relationships matching only background statements were counted as errors (Section 2.6). All denotes all AI agent relationships, and ≥3.5 those retained by the Annotation Score threshold used during database construction. Sites were matched with a ±5-residue tolerance. Wilson 95% confidence intervals are shown. <sup>1</sup>Site recall was calculated across all reference sites. <sup>2</sup>Site recall among recovered relationships was restricted to reference sites whose corresponding KS-PS relationship was recovered.

Without score filtering, the AI agent achieved a relationship precision of 85.61% and recall of 89.06% for phosphorylation, and a precision of 90.24% and recall of 89.02% for dephosphorylation, corresponding to F0.5 values of 86.28% and 90.00% (Table 4). Of the 27 incorrect relationships, 15 were extracted from statements only as background rather than as study findings; these relationships may be biologically valid but are not supported by evidence presented in the publication. Most remaining errors arose from protein misidentification, with enzyme family names assigned to unrelated UniProt entries (for example, GSK3 to CTPS1), consistent with the candidate-selection limitation discussed in Section 4. At least one relationship was extracted from 12 of the 91 phosphorylation and 4 of the 132 dephosphorylation publications without an eligible relationship. Applying the Annotation Score threshold of 3.5 used during database construction increased precision to 90.99% and 92.86% but reduced recall to 80.47% and 78.05%, respectively, with similar F0.5 values (88.67% and 89.46%). The threshold removed all phosphorylation errors arising from protein misidentification, whereas background-statement extractions accounted for 12 of the 15 remaining errors across both reaction types.

Without score filtering, site precision was 99.37% for phosphorylation and 91.18% for dephosphorylation. Site recall was 86.56% and 95.45%, respectively, among recovered relationships and 73.18% and 79.75% across all reference sites (Table 4).

### 3.6 Evidence-traceable biological use cases in PhosphoLink

The following use cases illustrate three complementary modes of biological exploration in PhosphoLink: examining a protein’s phosphorylation regulation and its individual sites, tracing evidence-linked phosphorylation chains across proteins, and reconstructing regulatory networks from a user-defined protein set.

#### 3.6.1 Protein-centric exploration of the Tau regulatory landscape

PhosphoLink enables users to explore the phosphorylation and dephosphorylation regulators of a protein and examine their supporting evidence. We selected Tau (MAPT), whose abnormal hyperphosphorylation is a characteristic feature of Alzheimer’s disease pathology [37]. The MAPT-centered analysis retrieved 120 regulatory relationships, comprising 105 phosphorylation and 15 dephosphorylation relationships at the protein or family level. These records provided an overview of Tau regulation and a starting point for examining individual phosphorylation sites.

The Tau-associated phosphorylation network contained 90 protein-level kinases (Figure 4A). Of these, 74 (82.2%) had documented autophosphorylation in PhosphoLink. This proportion was substantially higher than that among other protein-level kinases in the database (584/1,444, 40.4%; two-sided Fisher’s exact test, odds ratio = 6.81, P = 3.82 × 10⁻¹⁵). Thus, protein-centered exploration highlighted not only the kinases associated with Tau phosphorylation but also the prevalence of documented self-phosphorylation among these regulators.

**Figure 4.**
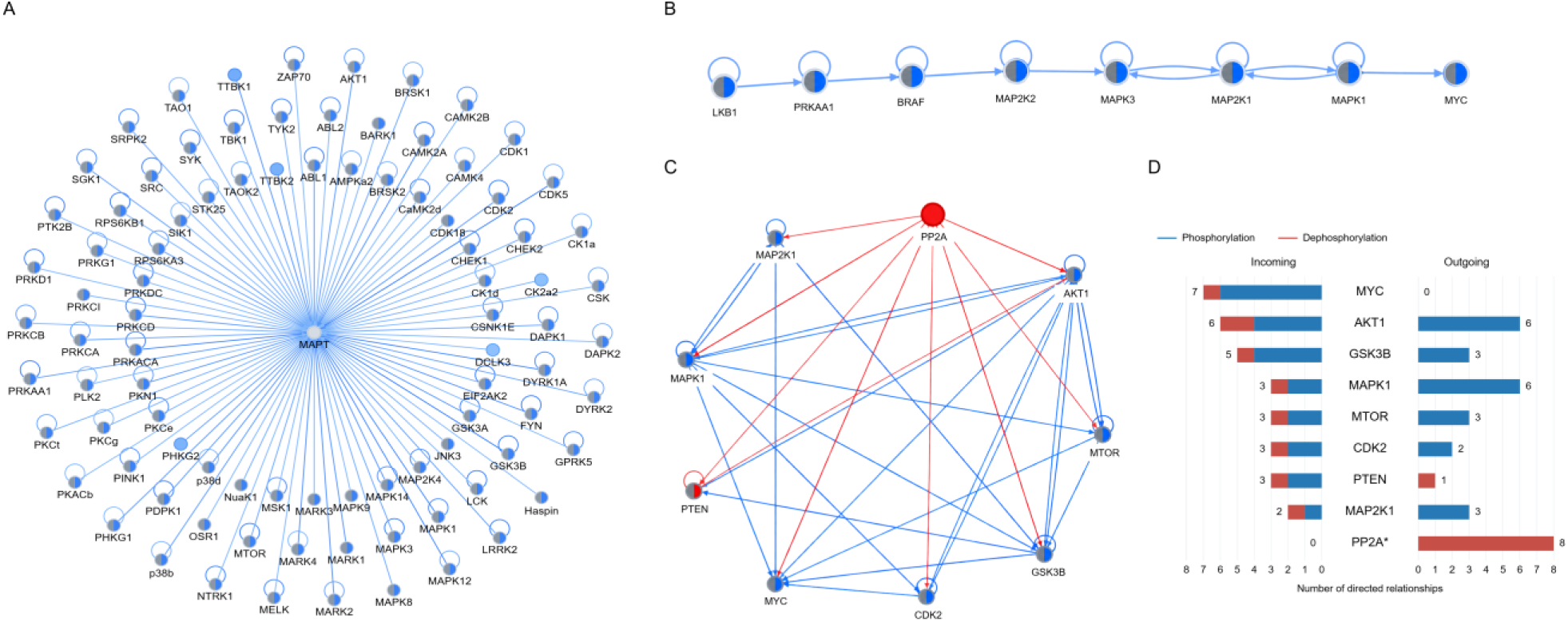
Evidence-traceable exploration of protein phosphorylation regulation in PhosphoLink. (A) Protein-centered exploration of the Tau (MAPT) kinase landscape. The MAPT-centered network includes 90 protein-level kinases with documented phosphorylation relationships to Tau. Nodes represent proteins, directed edges indicate phosphorylation relationships, and self-loops denote documented autophosphorylation. The absence of a self-loop indicates that no autophosphorylation record was found in the analyzed export, not that the protein cannot undergo autophosphorylation. (B) Upstream phosphorylation route linking MYC regulation to the LKB1-AMPK pathway. PhosphoLink traced the route LKB1 → PRKAA1 → BRAF → MAP2K2 → MAPK3 → MAP2K1 → MAPK1 → MYC, connecting LKB1-AMPK energy-sensing signaling to phosphorylation-dependent MYC regulation through BRAF and MAPK signaling. (C) Reconstructed phosphorylation regulatory network from a prostate cancer-relevant protein panel. PhosphoLink reconstructed 39 directed regulatory relationships among eight individual proteins and the PP2A family, including seven self-regulatory relationships. Blue and red arrows indicate phosphorylation and dephosphorylation, respectively, and point toward the substrate. Protein placement does not reflect subcellular localization or pathway hierarchy. (D) Regulatory input and output patterns across the panel, based on the 32 relationships between distinct panel entries (i.e., excluding the seven self-regulatory relationships shown in panel C). The annotation reports AKT1’s normalized directed betweenness centrality, calculated using unweighted directed shortest paths with self-loops excluded.

We next focused on T217, whose phosphorylated form has established value as an Alzheimer’s disease biomarker [38]. PhosphoLink linked site-specific records from multiple publications to their supporting evidence. *In vitro* studies reported T217 phosphorylation by CDK2 [39], CDK5 [40], and GSK3β [41]. An in vitro study showed that sequential phosphorylation of recombinant Tau by PKA and either SAPK4/p38δ or JNK2 in the presence of heparin generated the AT100 phospho-epitope, which requires phosphorylation at T212, S214, and T217 [42]. In Alzheimer’s disease patient-derived iPSC neurons, treatment with the NTRK1 inhibitor GW441756 reduced p-Tau217 [43]. By bringing these findings together, PhosphoLink enables users to move from a protein-level view of Tau regulation to site-specific evidence, compare reported kinase regulators of T217, and investigate the experimental basis for each relationship. The complete network and site-level data are provided in Supplementary Data S2A and S2B.

#### 3.6.2 Tracing an upstream phosphorylation regulatory chain to MYC

PhosphoLink enables upstream tracing through successive kinase-substrate relationships, connecting a target protein to more distant signaling pathways. MYC is a proto-oncogenic transcription factor that regulates cell growth and proliferation, and its dysregulation is implicated in many cancers [44]. Because phosphorylation regulates its activity and protein stability, we traced one upstream phosphorylation regulatory chain for further analysis (Figure 4B; detailed steps are provided in Supplementary Note S4).

The initial expansion recovered the MAP2K1-MAPK1-MYC chain [45, 46]. MAP2K1 (MEK1) phosphorylates and activates MAPK1 (ERK2) [47]. MAPK1 subsequently phosphorylates MYC at S62, a modification associated with MYC activation and stabilization [48–50]. PhosphoLink also identified feedback phosphorylation from MAPK1 to MAP2K1 [51] and self-phosphorylation of both kinases [47, 52]. These additional relationships highlight local feedback and kinase self-regulation around this chain.

Further upstream expansion extended the chain to LKB1 → PRKAA1 → BRAF → MAP2K2 → MAPK3 → MAP2K1 → MAPK1 → MYC (Figure 4B). This route connected LKB1-PRKAA1 signaling to MYC through BRAF and MEK-ERK signaling and includes feedback phosphorylation from MAPK3 to MAP2K1. PRKAA1 (AMPKα1) is the catalytic α1 subunit of AMPK, a central regulator of cellular energy homeostasis.

Published studies show that LKB1 phosphorylates and activates PRKAA1 [53]. As the catalytic subunit of AMPK, PRKAA1 phosphorylates BRAF at S729, attenuating downstream MEK-ERK signaling [54]. By connecting these published findings, PhosphoLink highlights a potential link between cellular energy regulation and MYC stability. The reported inhibitory effect of BRAF S729 phosphorylation on MEK-ERK signaling suggests a possible reduction in MYC S62 phosphorylation and stability following LKB1-PRKAA1 activation. This proposed effect on MYC remains a hypothesis based on evidence from independent studies.

#### 3.6.3 Network-centric reconstruction of phosphorylation regulation from a user-defined protein set

PhosphoLink enables users to reconstruct phosphorylation and dephosphorylation networks from a protein set of interest. We assembled a prostate cancer-relevant panel centered on MYC. This choice was informed by alterations in PTEN-associated signaling, compensatory interactions between PI3K-AKT-mTOR and MEK-ERK signaling, and disrupted PP2A regulation reported in prostate cancer [55–57]. The panel included MYC, MAP2K1, MAPK1, PTEN, AKT1, MTOR, GSK3B, CDK2, and the PP2A family. We used this panel to explore how the selected proteins and the PP2A family are connected to MYC regulation.

PhosphoLink reconstructed the relationships among these nine entries (Figure 4C). Excluding self-loops, the network contained 23 phosphorylation and 9 dephosphorylation relationships (Figure 4D). MYC received the most regulatory inputs, with six phosphorylation relationships and one dephosphorylation relationship. The PP2A family had documented dephosphorylation relationships with all eight other panel entries. This coverage reflects family-level evidence rather than the activity of a single PP2A holoenzyme. AKT1 had six incoming and six outgoing relationships. It also had the highest normalized directed betweenness centrality (0.339), placing it on more directed shortest paths between other panel members than any other protein.

The convergence of regulatory inputs on MYC provided a focus for biological interpretation. The network connected AKT1 to MYC through GSK3B and also included PP2A-mediated MYC dephosphorylation. Published studies show that AKT inhibits GSK3B (GSK3β) through phosphorylation, whereas GSK3B-mediated phosphorylation of MYC at T58 promotes MYC turnover [46, 58, 59]. PP2A-mediated removal of MYC S62 phosphorylation also contributes to MYC degradation, with B56α-containing PP2A complexes implicated in this regulation [60, 61]. These mechanisms explain how both phosphorylation and dephosphorylation can contribute to MYC stability.

By bringing these relationships together, PhosphoLink connects a user-defined protein list to a biological view of regulatory convergence on MYC. The supporting relationships come from multiple studies and do not establish their combined activity in a single prostate cancer context. Nevertheless, the network provides a basis for examining how phosphorylation and dephosphorylation relationships in this prostate cancer-relevant panel may jointly shape MYC stability.

## 4 Conclusion

In this study, we developed a benchmarked AI-agent framework for curating KS-PS relationships from the biomedical literature. The framework combines explicit evidence criteria, structured relationship extraction, UniProt-based protein and modification-site normalization, and human-in-the-loop prompt optimization. Prompt refinement was restricted to the training sets, retained configurations were compared on held-out validation sets, and the selected configuration was assessed on an independent test set. This design separates prompt refinement, configuration selection, and final evaluation.

The finalized AI agent achieved high relationship-level precision on the held-out validation sets while maintaining substantial recall for both phosphorylation and dephosphorylation extraction. On the independent test set, applying the Annotation Score threshold increased precision from 85.61% to 90.99% for phosphorylation and from 90.24% to 92.86% for dephosphorylation, while reducing recall from 89.06% to 80.47% and from 89.02% to 78.05%, respectively. Literature-scale application of the AI agent, followed by Annotation Score filtering and cross-publication consolidation, yielded 19,885 relationships from 32,559 PubMed publications. Integration with seven existing resources produced PhosphoLink, supported by 47,373 publications. The AI agent substantially expanded coverage beyond existing resources, contributing 33.6% of PhosphoLink relationships and 15.3% of modification sites that were not represented in any of the seven existing resources. Manual evaluation of production records showed relationship accuracy of 81%-99% across Relationship Evidence Score ranges, supporting score-stratified accuracy estimates to guide interpretation.

The biological use cases further demonstrated how PhosphoLink can support practical exploration of phosphorylation-dependent regulation. Protein-centered analysis of Tau (MAPT) brought together its kinase regulators, highlighted documented kinase autophosphorylation among these kinases, and linked their regulatory relationships to site-specific evidence, including T217. Reconstruction from a prostate cancer-relevant protein panel revealed converging regulatory inputs to MYC. These examples illustrate how users can move from a protein or protein set to candidate regulators, site-specific evidence, and hypotheses for experimental investigation.

Several limitations should be considered when interpreting PhosphoLink. First, the evidence criteria do not uniformly establish direct catalysis. In addition to in vitro phosphorylation and dephosphorylation assays, the extraction rules accept substrate-specific changes in phosphorylation following overexpression, knockdown, or knockout of the enzyme. Such evidence supports enzyme-dependent regulation but cannot exclude effects mediated through intermediate proteins. Some relationships may therefore represent indirect regulatory effects. We preserved the supporting evidence text so that users can assess whether each relationship reflects direct catalysis or indirect regulation. Second, modification-site normalization remains error-prone when publications use isoform-specific or noncanonical numbering: site accuracy was 97.42% for direct canonical matches but 70.00% for sites requiring isoform-aware mapping or residue-search correction (Supplementary Table S6), and the ±5-residue tolerance used in benchmark evaluation may credit nearby but distinct residues. In addition, the AI agent consults the full text for sites only when the abstract reports none, so sites reported only in the full text can be missed when the abstract names another site. Third, the Annotation Score and Relationship Evidence Score are derived from LLM-reported confidence values and should not be interpreted as calibrated probabilities. Although the Annotation Score distinguished correct from incorrect records (AUC 0.870), the empirical accuracies reported for each score range provide a more direct basis for assessing reliability. Some relationships extracted from background statements received scores above the filtering threshold, even though the publications did not present experimental evidence supporting them. These extractions accounted for most remaining errors on the independent test set. Fourth, protein assignment may be influenced by assumptions embedded in the prompts. The extraction prompts default to human when the source text does not specify an organism, while the protein-identification prompts direct particular attention to the first-ranked UniProt candidate. These choices may favor human proteins or top-ranked entries when the evidence is ambiguous. Protein normalization accuracy is reported in Supplementary Table S5.

More broadly, our results demonstrate the potential of AI agents to support literature-scale biological curation within an evidence-controlled workflow. Combining explicit curation rules, human-guided prompt refinement, held-out validation, independent testing, source-level evidence preservation, and post-extraction quality control provides a practical framework for constructing biological knowledge resources that remain reviewable as they scale. PhosphoLink applies this framework to phosphorylation and dephosphorylation signaling, providing an evidence-traceable resource for organizing and exploring kinase- and phosphatase-substrate relationships reported across the biomedical literature.

## Data availability

PhosphoLink is freely available at https://www.phospholink.org. Supplementary Data S1–S3, including the PhosphoLink datasets, Tau-related datasets, and reference relationships used for evaluation, are available from Zenodo at https://doi.org/10.5281/zenodo.24541416 [62].

## Acknowledgements

This work was supported by the National Institutes of Health (NIH) under grant numbers R01-LM015024. We thank Yongfang Qin at the University of Missouri for her helpful discussions and assistance with preliminary data analysis. We also thank Shuai Zeng at the University of South Florida for helpful discussions.

