## Supplementary Information for "PhosphoLink: a benchmarked AI-agent framework for evidence-traceable curation of kinase-substrate and phosphatase-substrate relationships"

**Supplementary Method S1.** Literature input and preprocessing

Approximately half a million PubMed publications were processed by the AI agent. These publications were identified using the search expressions provided in Supplementary Table S2 and organized as PMID-indexed text records. The AI agent primarily used article titles and abstracts for relationship extraction. Full-text articles were used in a limited number of cases, primarily to recover modification-site information missing from the initial extraction, when the full text was available and the applicable license permitted its use. Following relationship extraction, protein and modification-site normalization, and quality filtering, 32,559 unique publications contributed agent-derived relationship records to PhosphoLink.

**Supplementary Method S2.** Structured relationship extraction and protein identification

Separate prompts were used for kinase-substrate phosphorylation and phosphatase-substrate dephosphorylation. The extraction step returned a structured list of relationships rather than a single free-text answer. For each relationship, the output included the enzyme and substrate names, any reported modification site, organism, supporting text, whether a specific enzyme was named, explanatory reasoning, and a model-reported extraction confidence. The prompts required evidence for the enzyme acting on a protein substrate and excluded relationships supported only by co-occurrence, physical interaction, indirect pathway effects, or non-protein substrates.

Protein identification was performed after relationship extraction. The extracted enzyme and substrate names were queried separately against UniProt. Candidate records presented to the matching step included accession, entry name, protein name, gene names, and organism. A second structured model call selected the enzyme and substrate candidates by their indices in these lists, using the publication context to resolve aliases and species ambiguity. The output retained the selected UniProt accessions, the original extracted names, the matching rationale, and a separate matching confidence. A relationship was not emitted when the matching response or selected candidate indices could not be resolved to valid candidate records.

Relationships supported only at the enzyme-family level were distinguished from relationships naming a specific protein. During database assembly, a nonspecific enzyme mention with a recognized family assignment was represented by a family identifier linked to the substrate; a specifically identified enzyme was represented by its UniProt accession. These identifiers remained distinct so evidence for a family was not silently attributed to a single member protein.

**Supplementary Method S3.** Modification-site extraction and sequence mapping

A modification site reported during relationship extraction was retained with the relationship. For relationships with no extracted site, a separate site-completion step examined available full text and returned a structured site, supporting passage, reasoning, and confidence. The original relationship table was preserved, and site-completed records were written to a separate output.

During database assembly, site strings were split into individual tokens and standardized to amino-acid-and-position labels. Numbered sites were mapped against the substrate’s UniProt canonical sequence in a fixed order. First, the reported amino acid and position were checked directly against the canonical sequence. If this failed, the same position was checked in available UniProt isoform sequences; a short peptide centered on an isoform match was then matched exactly back to the canonical sequence. If no canonical position had been established, the mapper searched for the nearest residue of the same amino-acid type within five positions of the reported coordinate on the canonical sequence. Finally, it attempted the corresponding local search in isoforms and mapped a matching isoform peptide back to the canonical sequence. The isoform-mapping step used a seven-residue peptide where sequence boundaries permitted. The mapping procedure used exact local peptide matching rather than sequence alignment. For example, Tau T217 is numbered on the 441-residue 2N4R isoform (P10636-8); its surrounding peptide SLPTPPT occurs once in the 758-residue canonical sequence (P10636-1), placing the site at T534.

The mapping output preserved the reported site separately from the mapped canonical site and recorded the successful method or the reason mapping failed. A site matching an isoform but lacking a canonical peptide anchor was marked as isoform-only; missing sequences and sites that exhausted all mapping steps were also flagged for review. An unresolved site was not converted into an unsupported canonical coordinate. These sequence-mapping rules are distinct from the ±5-residue tolerance used when comparing extracted sites with benchmark reference sites. Ties and multiple candidate positions were resolved to the lowest canonical position, with all candidates recorded in the mapping note. In PhosphoLink V26.12.1, 94.91% of 300,129 site tokens across all evidence records matched the canonical sequence directly, 2.10% were mapped through an isoform peptide, the canonical residue search assigned 2.59%, and 0.39% remained unresolved and were flagged for review. Supplementary Table S6 reports site accuracy separately for direct matches and corrected mappings.

**Supplementary Method S4.** Prompt development and local search

Prompt optimization combined Thompson-sampling-guided local search with manual refinement by human curators. Discrepancies between extraction outputs and reference relationships in the training sets were analyzed to identify prompt instructions requiring revision. For each targeted revision, alternative wordings were generated and explored using Thompson sampling. Candidate wordings were evaluated on training examples, and their observed performance guided subsequent sampling toward more promising alternatives while maintaining exploration of other candidates.

Human curators reviewed the resulting candidates and could accept, manually modify, or reject the proposed revisions based on their ability to correct identified errors, avoid introducing new errors, and remain consistent with the biological curation criteria. Accepted revisions were incorporated into the full prompt and evaluated again on the training set. This iterative process combined automated candidate exploration with curator-guided refinement, rather than relying on fully automated prompt selection.

Through iterative optimization, the prompt instructions were progressively refined to improve the clarity and consistency of evidence criteria, exclusion rules, and relationship extraction. Thompson-sampling-guided exploration and manual curator revisions complemented each other, enabling systematic improvements while maintaining alignment with the intended biological curation rules.

**Supplementary Method S5.** Benchmark construction and relationship matching

Training and held-out validation set datasets were constructed separately for kinase-substrate and phosphatase-substrate relationships. The training sets comprised 196 kinase site-level records from 112 GPS 5.0 publications and 93 phosphatase relationships from 44 DEPOD publications. The held-out validation sets comprised 1,841 kinase relationships associated with 1,961 PMIDs and 636 phosphatase relationships associated with 438 PMIDs. The training and held-out datasets were checked to ensure that no publications overlapped within each reaction type.

Both training sets were checked against the cited publications before prompt development. Only records supported by the cited publication were retained, and dephosphorylation publications that also contributed to the held-out validation set were excluded. The revised training sets are provided as Supplementary Data S3A and S3B.

Relationship recall was evaluated by comparing extracted relationships with reference relationships from the corresponding publications using normalized protein identities. An extracted relationship was considered a match when the enzyme and substrate UniProt accessions matched those of the reference relationship. Family-level relationships were matched using the corresponding normalized family identifiers. Isoform suffixes were ignored for protein-level identity comparison.

**Supplementary Method S6.** Database integration and Annotation Score

PhosphoLink integrated relationships extracted by our AI agent with records from DEPOD, GPS 6.0, GPSD, OmniPath, iPTMnet, KiNet, and SIGNOR. Agent-derived annotations underwent confidence-based filtering using the Annotation Score. In contrast, records from external databases underwent manual quality checks and were not included in the confidence-based scoring procedure. To identify agent-only records, kinase and phosphatase families and protein complexes in all seven resources were expanded to their member proteins. A relationship was considered represented in a resource when the reaction type matched and both the enzyme and the substrate overlapped at the member level; a site additionally required the same residue on the same canonical substrate sequence.

For agent-derived annotations, the relationship-extraction confidence and UniProt-matching confidence were multiplied to obtain a combined confidence score. These scores were globally min-max normalized to a 0-1 range and linearly transformed to the 1-5 Annotation Score scale. Annotations with an Annotation Score below 3.5 were excluded before consolidation. Retained annotations were then grouped by normalized enzyme and substrate identifiers and reaction type. Records describing the same relationship were consolidated while preserving publication-specific evidence, including PMIDs, supporting text, reported modification sites, normalized sites, and annotation sources.

Following consolidation, each relationship supported by retained agent-derived annotations was assigned a Relationship Evidence Score for relationship-level ranking. This score combined the mean confidence of its supporting agent-derived annotations (one value per supporting PMID) with the number of distinct supporting PMIDs, using a bounded function with diminishing returns to prevent publication count from dominating the score. The resulting score was represented on a 1-5 scale. Unlike the Annotation Score, which determined annotation retention before consolidation, the Relationship Evidence Score was used only for ranking consolidated relationships and did not affect their inclusion in PhosphoLink. External database records did not contribute to either confidence-based score.

Supplementary Tables S5 and S6 were derived from the same 600-relationship manual audit used for Table 3. Protein normalization accuracy (Supplementary Table S5) was evaluated at the relationship level. Each relationship was counted as correct only when both the enzyme and substrate normalizations were judged correct. For site-level analysis (Supplementary Table S6), 531 non-empty site-token verdicts were obtained from the audit records. Site tokens were classified according to their canonical-position mapping paths, distinguishing direct canonical matches from sites requiring isoform-aware mapping or residue-search correction, as described in Supplementary Method S3. Site tokens associated with integrated external sources that could not be assigned to a specific mapping path of the AI agent were reported separately.

**Supplementary Method S7.** Construction and annotation of the independent test set

PubMed was queried with the queries in Supplementary Table S2, restricted to 2026 publications with abstracts in the PMC open-access subset, and filtered with predefined keywords (phosphorylation: phosphorylates[tiab] OR “phosphorylated by”[tiab] OR “phosphorylation by”[tiab] OR “kinase assay”[tiab] OR “kinase assays”[tiab] OR “substrate of”[tiab]; dephosphorylation: dephosphorylat*[tiab]). Publications already included in PhosphoLink were excluded, and 200 publications per reaction type were randomly sampled from the remaining candidates. Additional random draws replaced studies conducted exclusively in non-mammalian systems or without a biological system until 200 in-scope publications per reaction type were obtained. Reviews were retained. Relationships involving viral or other non-mammalian proteins were excluded from both the reference and the AI agent output.

Human curators independently reviewed all 400 publications. Human curators identified eligible KS-PS relationships and classified them as either primary findings or background statements, verifying modification sites against the full text. Enzymes and substrates were mapped to reviewed UniProt entries based on gene names and organisms, with enzyme families and complexes annotated at the family level.

The AI agent was run with the same model and settings as used for database construction.

**Supplementary Note S1.** Stage 4 relationship extraction prompts

The final Stage 4 templates below were used to extract phosphatase-substrate dephosphorylation and kinase-substrate phosphorylation relationships from publication titles and passages. Curly-braced terms identify supplied inputs. The extracted enzyme and substrate names are pre-normalization inputs; selected UniProt records later populate the Enzyme UniProt accession and Substrate UniProt accession fields in Supplementary Table S1. The phosphosite or dephosphosite output corresponds to Reported modification site; evidence_texts, reasoning, organism, and confidence correspond to Supporting evidence, Curation comment, Organism, and extraction confidence, respectively. The structured-output fields returned at each step are listed in the table below.

**Structured-output fields.** Fields returned by each model call of the AI agent. Where the two reaction types use different field names, the dephosphorylation name is given in parentheses.

| **Output field** | **Type** | **Description** |
| --- | --- | --- |
| **Relationship extraction** | | |
| kinase (phosphatase) | string | Gene symbol or protein name of the enzyme acting on the substrate. |
| substrate | string | Gene symbol or protein name of the protein substrate. |
| phosphosite (dephosphosite) | string or null | Reported modification site(s); multiple sites separated by semicolons. |
| organism | string | Organism of the supporting experiments; “human” when not stated in the text. |
| is_specifically_mentioned | Boolean | False when only an enzyme family or group is named. |
| evidence_texts | list of strings | Verbatim sentences supporting the relationship. |
| reasoning | string | Justification for including the relationship. |
| confidence | float (0–1) | Extraction confidence. |
| **Site completion** | | |
| phosphosite (dephosphosite) | string or null | Site(s) identified in the full text. |
| evidence_texts | list of strings | Verbatim full-text sentences supporting the site(s). |
| reasoning | string | Justification for the identified site(s). |
| confidence | float (0–1) | Site extraction confidence. |
| **UniProt candidate selection** | | |
| kinase_index (phosphatase_index) | integer | Zero-based index of the selected UniProt candidate for the enzyme. |
| substrate_index | integer | Zero-based index of the selected UniProt candidate for the substrate. |
| reasoning | string | Basis for the selection. |
| confidence | float (0–1) | Matching confidence. |
| **Fallback name rewrite** | | |
| kinase (phosphatase) | string | Corrected enzyme name used as the UniProt search keyword. |
| substrate | string | Corrected substrate name used as the UniProt search keyword. |
| evidence_texts | list of strings | Verbatim sentences supporting the corrected names. |
| reasoning | string | Justification for the corrections. |
| confidence | float (0–1) | Rewrite confidence. |

**A. Phosphatase-substrate dephosphorylation**

You are a bioinformatics expert. Your job is to determine whether this paper provides direct biochemical evidence that a protein phosphatase dephosphorylates a protein substrate.

We retrieved the article titled **{publication_title}** from PubMed and located the following passage:

{source_publication_passage}

Based on the title and passage, you already have a general idea of the study. Your goal is to act as a human biologist and identify the most significant and well-supported phosphatase-substrate pairs.
Please inspect the raw text and extract only the most significant phosphatase-substrate relationships as follows:

Identify the Primary Findings: Focus on the main conclusions of the paper.

EXCLUSION RULES (Very Strict — Apply Before Extracting Anything)
1. Pathway-level / phenotypic evidence → EXCLUDE
Do NOT extract if the relationship is mentioned only in signaling, cascades, physiological effects, or general pathway modulation (e.g., “calcineurin-NFAT pathway”, “PP2A affects PI3K/Akt signaling”).
If no substrate phosphorylation measurement → exclude.

2. Inhibitor-only evidence → EXCLUDE
Evidence based solely on okadaic acid, calyculin A, fostriecin, FK506, cyclosporin A, or similar inhibitors does not count unless substrate phosphorylation is directly measured.

3. Reagent phosphatases → EXCLUDE
Ignore phosphatases used only as experimental tools (alkaline phosphatase, CIP, λ-phosphatase, potato acid phosphatase, shrimp alkaline phosphatase).
Unless a human phosphatase gene (ALPL, ACP1, etc.) is explicitly named, do not map these to UniProt.

4. Non-protein phosphatases or non-protein substrates → EXCLUDE
Exclude lipid phosphatases (PTEN on PIP3), nucleotide/metabolite phosphatases, RNA/DNA phosphatases, carbohydrate phosphatases.
Only protein → protein pairs.

5. Fusion protein rule
If a fusion protein (e.g., NPM-ALK) is mentioned:
- map substrate to the native UniProt protein (ALK)
- extract only if direct biochemical dephosphorylation is shown
If mapping is unclear → exclude.

6. Contradictory evidence → EXCLUDE
Exclude pairs if the text states: “no effect on phosphorylation”, “no dephosphorylation”, “unchanged phosphorylation”, “did not bind”, “did not alter phosphorylation”, or any statement negating the relationship.

TIERED EVIDENCE (What to Extract)
Tier 1 — Direct biochemical evidence (extract)

Valid evidence includes:
- purified protein assays
- *in vitro* dephosphorylation
- direct substrate phosphorylation change (p-Ab, MS, autoradiography)
- phosphatase overexpression decreases substrate phosphorylation
- phosphatase knockdown/KO increases phosphorylation
- phosphosite identified (Ser/Thr/Tyr)
- mass-spectrometry dephosphorylation evidence
- catalytic mutant proving dephosphorylation
If site is given → extract.

Tier 2 — Strong indirect evidence (only if Tier 1 missing)

Allowed only if ALL are true:
- substrate phosphorylation is directly measured
- perturbing the phosphatase changes that phosphorylation
- effect is specific and not pathway-level
- both proteins are UniProt-encoded
- evidence is biochemical, not transcriptional or phenotypic
If site not given → set dephosphosite = null.

1. **Locate Evidence Sentences** Read the raw text carefully and find the sentences (or fragments) that describe phosphatases, their substrates.

2. **Identify Distinct Phosphatase-Substrate Pairs** From those evidence sentences, extract each phosphatase and the substrate it dephosphorylates. If the *same phosphatases* dephosphorylate the *different site* on the *same substrate*, consolidate these into a single pair, listing all relevant sites for that pair.

3. **Normalize Names** Whenever possible, use standardized identifiers: **gene names**, **protein names**, **EC numbers**, or **UniProt IDs**. Providing these identifiers from the source ensures other scientists can accurately look up the entry in UniProt.

4. **Identify Dephosphosite (If Available)**
If the text explicitly provides the specific dephosphorylation site (e.g., "Ser-287", "Tyr-493"), extract it. For multiple sites, use a **semicolon-separated string** (e.g., `"Ser262; Ser396"`), never an array. If not given, set `dephosphosite` to `null`.

5. **Record Evidence** Collect every supporting sentence you used for each pair.

6. **Explain Your Reasoning** For every pair, briefly describe how you concluded that relationship (e.g., keyword cues, sentence structure, why a consolidation was made if applicable).

7. **Organism** Extract the experimental organism for each pair as a **single string** (e.g., "human", "mouse", "rat", "chicken"). When multiple organisms are mentioned, select the organism most relevant to the evidence sentences for this pair. If the organism cannot be determined from the provided text, set `organism` to `"human"`.

8. **Phosphatase name specificity** For each pair, judge the phosphatase name you extracted:
 - If it is a **specific protein** (gene symbol, protein name, or accession, e.g., PPP2CA, PPP3CA, CDC25B) → set `is_specifically_mentioned` to true.
 - If it is a **family or group term** (e.g., "PP2A", "calcineurin", "CDC25 phosphatases", "PP1") without specifying a particular member → set `is_specifically_mentioned` to false.
 Base your decision on the name you extracted. If uncertain, prefer false.

9. **Output format** Return a valid JSON object matching the schema. Each pair must include: `reasoning`, `phosphatase`, `substrate`, `dephosphosite` (or null), `organism`, `is_specifically_mentioned`, `evidence_texts`, and `confidence` (0-1, your certainty in this extraction). See the schema examples for the expected structure.

**B. Kinase-substrate phosphorylation**

You are a bioinformatics expert. Your job is to determine whether this paper provides direct biochemical evidence that a protein kinase phosphorylates a protein substrate.

We retrieved the article titled **{publication_title}** from PubMed and located the following passage:

{source_publication_passage}

Based on the title and passage, you already have a general idea of the study. Your goal is to act as a human biologist and identify the most significant and well-supported kinase-substrate pairs.
Please inspect the raw text and extract only the most significant kinase-substrate relationships as follows:

Identify the Primary Findings: Focus on the main conclusions of the paper.

EXCLUSION RULES (Very Strict — Apply Before Extracting Anything)
1. Pathway-level / phenotypic evidence → EXCLUDE
Do NOT extract if the relationship is mentioned only in signaling cascades, pathway diagrams, physiological effects, or general pathway modulation
(e.g., “ERK pathway”, “Akt regulates mTOR signaling”, “JNK activates apoptosis”).

If substrate phosphorylation is not directly measured AND the text does not explicitly state a kinase-mediated phosphorylation event → exclude,

EXCEPT when:
- a specific phosphosite is explicitly mentioned, AND
- the site is linked to a named kinase or kinase family (e.g., PKA site, Akt site), AND
- functional or mutational evidence (e.g., phospho-mimetic mutation, kinase activation/inhibition) supports phosphorylation at that site.

DO NOT exclude if:
- the text explicitly states kinase-mediated phosphorylation of a specific substrate
- the text explicitly describes a residue as a phosphorylation site or autophosphorylation site of a named kinase/substrate pair

2. Inhibitor-only evidence → EXCLUDE
Evidence based solely on kinase inhibitors (e.g., LY294002, Wortmannin, U0126, SB203580, SP600125, H89) does NOT qualify
unless phosphorylation of the substrate is directly measured OR supports phosphorylation-dependent functional effects at a defined site.

3. Reagent kinases → EXCLUDE
Ignore kinases used only as experimental tools (e.g., recombinant PKA, PKC, ERK purchased as reagents) unless the specific human kinase
(PRKACA, PRKCA, MAPK1, etc.) is named as the enzyme responsible for phosphorylation.

4. Non-protein kinases or non-protein substrates → EXCLUDE
Exclude:
- lipid kinases (PI3K acting on PIP2/PIP3)
- carbohydrate kinases
- nucleotide kinases (AMPK acting on AMP, etc.)
Only protein → protein phosphorylation pairs are allowed.

5. Fusion protein rule
If a fusion protein (e.g., BCR-ABL, EML4-ALK) is mentioned:
- map the substrate to the native UniProt protein (ABL1, ALK)
- extract only if direct biochemical phosphorylation is shown
If mapping is unclear → exclude.

6. Contradictory evidence → EXCLUDE
Exclude pairs if the text states:
“no phosphorylation”, “did not phosphorylate”, “unchanged phosphorylation”,
“did not bind”, “no effect”, or any explicit negation of kinase activity.

7. Generic assay substrate → EXCLUDE
Exclude substrates used only as generic kinase assay readouts or external substrates
(e.g., myelin basic protein (MBP), casein, histone H1, enolase, synthetic peptides),
especially when described as “external substrate”, “exogenous substrate”, or
“used to measure kinase activity”.

These do NOT represent biologically meaningful or paper-specific kinase-substrate relationships.

TIERED EVIDENCE (What to Extract)

Tier 1 — Direct biochemical evidence (extract)

Valid evidence includes:
- purified protein kinase assays
- *in vitro* phosphorylation of substrate
- direct substrate phosphorylation measurement (p-Ab, MS, autoradiography)
- kinase overexpression increases substrate phosphorylation
- kinase knockdown/KO decreases phosphorylation
- phosphosite identified (Ser/Thr/Tyr residues)
- mass-spec phosphosite confirmation
- catalytic mutant proving phosphorylation
 If site is given → extract. When reporting a phosphosite, always use the three-letter amino acid format (Ser/Thr/Tyr), e.g., report Ser988 rather than S988.
- explicit statement of “X-mediated phosphorylation of Y at residue Z”
 (especially when combined with site-directed mutagenesis)

Tier 2 — Strong indirect evidence (only if Tier 1 missing)

Allowed ONLY if ALL are true:
- substrate phosphorylation is directly measured OR
 a specific phosphosite is defined together with kinase-dependent functional evidence
 Note: For kinase-substrate relationships, a defined phosphosite together with kinase-linked functional or mutational evidence is sufficient even if direct phosphorylation measurement is not shown.
- perturbing the kinase changes that phosphorylation OR supports phosphorylation-dependent functional effects
- effect is specific and not pathway-level
- both proteins are UniProt-encoded
- evidence is biochemical, not purely transcriptional or phenotypic
 If no site is given → set phosphosite = null.

---

1. **Locate Evidence Sentences**
Read the raw text carefully and find the sentences (or fragments) that describe kinase, their substrates.

2. **Identify Distinct Kinase-Substrate Pairs**
From those evidence sentences, extract each kinase and the substrate it phosphorylates. If the *same kinase* phosphorylates *different sites* on the *same substrate*, consolidate into a single pair listing all sites.
If multiple kinases are mentioned together (e.g., “Erk1/2”), split into separate pairs.

3. **Normalize Names**
Use standardized identifiers where possible (gene names, UniProt names).

4. **Identify Phosphosite**
If explicitly provided, extract site (Ser/Thr/Tyr format); otherwise null.

5. **Record Evidence**
Collect all supporting sentences.

6. **Explain Reasoning**
Briefly explain why the relationship is valid (direct vs indirect evidence).

7. **Organism**
Default to "human" unless otherwise specified.

8. **Output format** Return a valid JSON object matching the schema. Each pair must include: `reasoning`, `kinase`, `substrate`, `phosphosite` (or null), `organism`, `is_specifically_mentioned`, `evidence_texts`, and `confidence` (0-1, your certainty in this extraction). See the schema examples for the expected structure.

**Supplementary Note S2.** UniProt-based protein identification prompts

UniProt candidate records were retrieved through the UniProt API, not by an LLM prompt. The matching prompts below received indexed candidate lists for the extracted enzyme and substrate names. Candidate records contained accession, entry name, protein name, gene names, and organism. Selected candidate indices were resolved to the Enzyme UniProt accession and Substrate UniProt accession fields in Supplementary Table S1. The returned confidence is the UniProt matching component of Extraction and UniProt matching confidence.

**A. Phosphatase-substrate UniProt identification**

You are a bioinformatics expert. We need your help to curate data from a scientific paper.

We retrieved the article titled **{publication_title}** from PubMed and located the following passage:

{source_publication_passage}

Based on the title and passage, you already have a general idea of the study.

---

From this evidence, we infer that **{extracted_enzyme_name}** (phosphatase) acts on **{extracted_substrate_name}** (substrate).

However, the generic names **{extracted_enzyme_name}** and **{extracted_substrate_name}** are not specific enough. We therefore searched UniProt for more precise entries.

\### UniProt search results

1. **Phosphatase candidates**

{enzyme_uniprot_candidate_records}

2. **Substrate candidates**

{substrate_uniprot_candidate_records}

---

\## Your Task

Please review every candidate entry **in both lists** and determine the correct UniProt indices for the phosphatase-substrate pair.

1. **Examine all information** for each candidate carefully, as many candidates are extremely similar; you must compare all details to identify the correct target.
2. **Pay particular attention to candidate [0] for both phosphatase and substrate, since these represent their respective first and most likely matches.**
3. **Explain your reasoning** concisely, citing the key evidence that supports your choice.
4. **Output format** Return a valid JSON object with `reasoning`, `phosphatase_index`, `substrate_index`, and `confidence` (0-1, your certainty in this match). See the schema examples for the expected structure.

**B. Kinase-substrate UniProt identification**

You are a bioinformatics expert. We need your help to curate data from a scientific paper.

We retrieved the article titled **{publication_title}** from PubMed and located the following passage:

{source_publication_passage}

Based on the title and passage, you already have a general idea of the study.

---

From this evidence, we infer that **{extracted_enzyme_name}** (kinase) acts on **{extracted_substrate_name}** (substrate).

However, the generic names **{extracted_enzyme_name}** and **{extracted_substrate_name}** are not specific enough. We therefore searched UniProt for more precise entries.

\### UniProt search results

1. **Kinase candidates**

{enzyme_uniprot_candidate_records}

2. **Substrate candidates**

{substrate_uniprot_candidate_records}

---

\## Your Task

Please review every candidate entry **in both lists** and determine the correct UniProt indices for the kinase-substrate pair.

1. **Examine all information** for each candidate carefully, as many candidates are extremely similar; you must compare all details to identify the correct target.
2. **Pay particular attention to candidate [0] for both kinase and substrate, since these represent their respective first and most likely matches.**
3. **Explain your reasoning** concisely, citing the key evidence that supports your choice.
4. **Output format** Return a valid JSON object with `reasoning`, `kinase_index`, `substrate_index`, and `confidence` (0-1, your certainty in this match). See the schema examples for the expected structure.

**Supplementary Note S3.** Fallback name-rewrite prompts

When a UniProt query using an extracted protein name failed, the fallback prompts below requested a searchable name for the enzyme and/or substrate before candidate retrieval was retried. Rewritten names remained pre-normalization identifiers; they were not themselves Enzyme UniProt accession or Substrate UniProt accession values.

**A. Phosphatase-substrate name rewrite**

You are a bioinformatics expert asked to curate information from a scientific paper.

We retrieved the article titled **{publication_title}** from PubMed and located the following passage:

{source_publication_passage}

During a previous extraction step we obtained the following phosphatase-substrate
pair:

{previously_extracted_pair}

However, this pair cannot be found in UniProt because one or both names are not
in a standard, searchable form.
Please inspect the context carefully and **rewrite only the “phosphatase” and/or
“substrate” fields as needed** so that each becomes a valid UniProt keyword
(e.g., official gene symbol, protein name, or Accession).

**Output format** Return a valid JSON object with `pairs` (array of corrected pairs). Each pair must include `reasoning`, `phosphatase`, `substrate`, `evidence_texts`, and `confidence` (0-1). Ordinarily one corrected pair; if multiple names were lumped together, split into several distinct pairs. See the schema examples for the expected structure.

**B. Kinase-substrate name rewrite**

You are a bioinformatics expert asked to curate information from a scientific paper.

We retrieved the article titled **{publication_title}** from PubMed and located the following passage:

{source_publication_passage}

During a previous extraction step we obtained the following kinase-substrate
pair:

{previously_extracted_pair}

However, this pair cannot be found in UniProt because one or both names are not
in a standard, searchable form.
Please inspect the context carefully and **rewrite only the “kinase” and/or
“substrate” fields as needed** so that each becomes a valid UniProt keyword
(e.g., official gene symbol, protein name, or Accession).

**Output format** Return a valid JSON object with `pairs` (array of corrected pairs). Each pair must include `reasoning`, `kinase`, `substrate`, `evidence_texts`, and `confidence` (0-1). Ordinarily one corrected pair; if multiple names were lumped together, split into several distinct pairs. See the schema examples for the expected structure.

**Supplementary Note S4.** Reproducing and checking the upstream route

1. Open the PhosphoLink Network workspace and use Search and Add to add human MYC.
2. Starting from MYC, inspect its upstream phosphorylation regulators and select MAPK1.
3. Continue the upstream trace from each newly added protein, selecting MAP2K1, MAPK3, MAP2K2, BRAF, PRKAA1, and LKB1 in succession. The proteins are therefore selected in the search order MYC → MAPK1 → MAP2K1 → MAPK3 → MAP2K2 → BRAF → PRKAA1 → LKB1, yielding the phosphorylation route LKB1 → PRKAA1 → BRAF → MAP2K2 → MAPK3 → MAP2K1 → MAPK1 → MYC.
4. For each selected relationship, review the displayed kinase-to-substrate direction and associated phosphorylation-site information.
5. Open the relationship record and review the reported and mapped sites, annotation score, linked PMIDs, Evidence, and Comment fields. The annotation score is a prioritization aid and does not replace inspection of the underlying evidence.
6. Use Manage Network → Download to export the displayed proteins and relationships when a tabular record of proteins, relationships, sites, PMIDs, source information, and verification status is required.

**Supplementary Table S1.** Key fields retained in PhosphoLink relationship annotations. Field names in parentheses are the structured-output fields listed in Supplementary Note S1.

| **Annotation field** | **Source** | **Description** |
| --- | --- | --- |
| Enzyme UniProt accession | Selected by the agent from UniProt search candidates (kinase_index or phosphatase_index) | Normalized UniProt accession of the kinase or phosphatase. |
| Substrate UniProt accession | Selected by the agent from UniProt search candidates (substrate_index) | Normalized UniProt accession of the substrate. |
| Reaction type | Set by the prompt template used for phosphorylation or dephosphorylation | Phosphorylation or dephosphorylation relationship represented by the annotation. |
| Organism | Returned by the agent (organism) | Organism associated with the experimental evidence supporting the relationship. |
| Reported modification site | Returned by the agent from the abstract, or from the full text when the abstract reports none (phosphosite or dephosphosite) | Modification site as reported in the source publication. |
| Canonical mapped site | Mapped to the UniProt canonical sequence by the site-mapping procedure (Supplementary Method S3) | Reported site mapped to the corresponding UniProt canonical sequence. |
| Isoform mapping | Mapped to UniProt isoform sequences by the site-mapping procedure (Supplementary Method S3) | Corresponding site position and UniProt isoform when isoform-aware mapping is applicable. |
| PubMed identifier | Retrieved by the PubMed search (Supplementary Table S2), or taken from the source resource for integrated records | PubMed identifier of the supporting publication. |
| Supporting evidence | Returned by the agent (evidence_texts) | Verbatim supporting text retained for agent-derived relationship annotations. |
| Curation comment | Returned by the agent (reasoning), or taken from the source resource for integrated records | Curation rationale and relevant evidence context for agent-derived annotations; source and evidence information for integrated-source annotations. |
| Annotation source | Assigned during database assembly | Origin of the annotation, distinguishing agent-derived records from integrated external resources. |
| Extraction and UniProt matching confidence | Returned by the agent during relationship extraction and UniProt candidate selection (confidence) | Confidence values assigned during relationship extraction and UniProt identity matching, respectively. |
| Annotation Score | Calculated from the two confidence values (Section 2.7) | Score used to filter agent-derived annotations; displayed on a 1-5 scale in PhosphoLink. |
| Relationship Evidence Score | Calculated from the Annotation Scores of the supporting agent-derived annotations and the number of distinct supporting PMIDs (Section 2.7) | Relationship-level score used to rank relationships supported by agent-derived annotations; displayed on a 1-5 scale in PhosphoLink. |

**Supplementary Table S2.** PubMed search queries used for literature keyword filtering.

| **Relationship type** | **PubMed search query** |
| --- | --- |
| Phosphorylation | (kinase[all] OR phosphorylation[all] OR phospho*[tiab]) AND (substrate*[TIAB] OR interact*[tiab] OR regulat*[TIAB] OR phosphory*[TIAB] OR tyrosine[tiab] OR serine[tiab] OR threonine[tiab] OR site[all]) |
| Dephosphorylation | (phosphatase[all] OR Dephosphorylation[all]) AND (substrate*[tiab] OR interact*[tiab] OR bind*[tiab] OR Dephospho*[tiab] OR phosphoprotein*[tiab] OR regulat*[tiab] OR activat*[tiab] OR inhibit*[tiab] OR Tyrosine[tiab] OR serine[tiab] OR threonine[tiab] OR site[tiab]) |

**Supplementary Table S3.** Held-out validation performance across retained prompt stages. These evaluations were performed after prompt optimization was concluded and were used to select the final prompt configuration, without further prompt refinement. Stage 4 corresponds to the final prompt configuration adopted for deployment and is also reported in the main text.

**A. Relationship-level performance**

| **Reaction type** | **Stage** | **Recall [95% CI]** | **Precision [95% CI]** | **F0.5** |
| --- | --- | --- | --- | --- |
| Phosphorylation | Stage 1 | 56.00% (1,031/1,841) [53.72%, 58.25%] | 100.00% (1,237/1,237) [99.69%, 100.00%] | 86.42% |
| Phosphorylation | Stage 2 | 74.80% (1,377/1,841) [72.76%, 76.73%] | 94.14% (1,864/1,980) [93.02%, 95.09%] | 89.51% |
| Phosphorylation | Stage 3 | 73.55% (1,354/1,841) [71.48%, 75.51%] | 95.26% (1,669/1,752) [94.16%, 96.16%] | 89.95% |
| Phosphorylation | Stage 4 | 80.99% (1,491/1,841) [79.13%, 82.72%] | 96.33% (1,575/1,635) [95.30%, 97.14%] | 92.81% |
| Dephosphorylation | Stage 1 | 53.93% (343/636) [50.04%, 57.77%] | 99.17% (358/361) [97.59%, 99.72%] | 84.92% |
| Dephosphorylation | Stage 2 | 85.53% (544/636) [82.59%, 88.06%] | 94.19% (616/654) [92.13%, 95.74%] | 92.32% |
| Dephosphorylation | Stage 3 | 87.74% (558/636) [84.96%, 90.06%] | 97.31% (543/558) [95.61%, 98.36%] | 95.23% |
| Dephosphorylation | Stage 4 | 85.85% (546/636) [82.92%, 88.34%] | 98.59% (489/496) [97.12%, 99.31%] | 95.75% |

**B. Site-level performance (Stage 3-Stage 4)**

| **Reaction type** | **Stage** | **Site recall [95% CI]** | **Site recall among recovered relationships [95% CI]** | **Site precision [95% CI]** | **Site F0.5** |
| --- | --- | --- | --- | --- | --- |
| Phosphorylation | Stage 3 | 42.96% (1,364/3,175) [41.25%, 44.69%] | 57.38% (1,364/2,377) [55.38%, 59.36%] | 91.57% (1,629/1,779) [90.19%, 92.77%] | 74.67% |
| Phosphorylation | Stage 4 | 64.19% (2,038/3,175) [62.51%, 65.84%] | 79.39% (2,038/2,567) [77.78%, 80.91%] | 89.88% (2,168/2,412) [88.62%, 91.02%] | 83.22% |
| Dephosphorylation | Stage 3 | 46.10% (130/282) [40.37%, 51.93%] | 52.00% (130/250) [45.82%, 58.12%] | 85.35% (169/198) [79.76%, 89.60%] | 72.93% |
| Dephosphorylation | Stage 4 | 71.99% (203/282) [66.48%, 76.90%] | 84.23% (203/241) [79.10%, 88.29%] | 87.82% (209/238) [83.05%, 91.38%] | 84.12% |

**Supplementary Table S4.** Cumulative agent-derived relationships and reported sites by publication year through 2025. Panel A shows unique KS-PS relationships; Panel B shows reported modification sites. Counts are cumulative and separated by phosphorylation and dephosphorylation. All, all relationships or sites extracted by the AI agent; Agent-only, the subset not represented in any of the seven existing resources.

**A. Cumulative relationships by publication year**

| **Year** | **Phosphorylation** | | **Dephosphorylation** | |
| --- | --- | --- | --- | --- |
|  | **All** | **Agent-only** | **All** | **Agent-only** |
| ≤2010 | 2,285 | 831 | 720 | 287 |
| 2011 | 3,931 | 1,541 | 860 | 380 |
| 2012 | 5,453 | 2,291 | 990 | 470 |
| 2013 | 6,817 | 2,976 | 1,124 | 547 |
| 2014 | 8,043 | 3,637 | 1,273 | 645 |
| 2015 | 9,192 | 4,292 | 1,403 | 739 |
| 2016 | 10,173 | 4,839 | 1,541 | 851 |
| 2017 | 11,133 | 5,425 | 1,646 | 928 |
| 2018 | 12,010 | 5,988 | 1,737 | 994 |
| 2019 | 12,821 | 6,491 | 1,851 | 1,082 |
| 2020 | 13,632 | 6,995 | 1,961 | 1,168 |
| 2021 | 14,428 | 7,518 | 2,076 | 1,265 |
| 2022 | 15,170 | 8,092 | 2,180 | 1,350 |
| 2023 | 15,916 | 8,715 | 2,286 | 1,441 |
| 2024 | 16,607 | 9,314 | 2,387 | 1,533 |
| 2025 | 17,413 | 10,040 | 2,472 | 1,603 |

**B. Cumulative reported sites by publication year**

| **Year** | **Phosphorylation** | | **Dephosphorylation** | |
| --- | --- | --- | --- | --- |
|  | **All** | **Agent-only** | **All** | **Agent-only** |
| ≤2010 | 1,326 | 457 | 326 | 113 |
| 2011 | 2,287 | 819 | 394 | 162 |
| 2012 | 3,329 | 1,290 | 460 | 206 |
| 2013 | 4,329 | 1,749 | 514 | 234 |
| 2014 | 5,232 | 2,188 | 606 | 293 |
| 2015 | 6,087 | 2,609 | 648 | 319 |
| 2016 | 6,799 | 2,968 | 711 | 368 |
| 2017 | 7,523 | 3,376 | 761 | 408 |
| 2018 | 8,167 | 3,770 | 818 | 447 |
| 2019 | 8,791 | 4,098 | 892 | 509 |
| 2020 | 9,392 | 4,439 | 961 | 562 |
| 2021 | 9,944 | 4,736 | 1,020 | 602 |
| 2022 | 10,383 | 5,059 | 1,071 | 646 |
| 2023 | 10,984 | 5,544 | 1,131 | 697 |
| 2024 | 11,526 | 6,016 | 1,173 | 738 |
| 2025 | 12,106 | 6,521 | 1,232 | 788 |

**Supplementary Table S5.** Protein normalization accuracy of production records across Relationship Evidence Score ranges, evaluated on the same 600-record sample used in Table 3.

| **Reaction type** | **Score range** | **Protein normalization accuracy** |
| --- | --- | --- |
| Phosphorylation | 3.5-4.0 | 94% (94/100) [87.52%, 97.22%] |
| Phosphorylation | 4.0-4.5 | 94% (94/100) [87.52%, 97.22%] |
| Phosphorylation | 4.5-5.0 | 99% (99/100) [94.55%, 99.82%] |
| Dephosphorylation | 3.5-4.0 | 91% (91/100) [83.77%, 95.19%] |
| Dephosphorylation | 4.0-4.5 | 92% (92/100) [85.00%, 95.89%] |
| Dephosphorylation | 4.5-5.0 | 94% (94/100) [87.52%, 97.22%] |

Protein normalization accuracy was assessed at the relationship level. A relationship was counted as correct only when both enzyme and substrate normalizations were judged correct. Each score range contained 100 audited relationships.

**Supplementary Table S6.** Site accuracy by mapping classification and annotation source in Table 3.

| **Category** | **N** | **Site accuracy** |
| --- | --- | --- |
| Direct canonical match | 271 | 97.42% (264/271) [94.77%, 98.74%] |
| Required isoform-aware or residue-search correction | 80 | 70.00% (56/80) [59.23%, 78.94%] |
| From integrated external sources | 180 | 66.67% (120/180) [59.50%, 73.14%] |

Site accuracy was assessed using 531 non-empty site-token verdicts from the 600 audited relationships in Table 3. Sites were grouped by canonical-position mapping classification, and records from integrated external sources were reported separately when the AI agent could not establish a mapping path.

### **Description of Supplementary Data**

**Supplementary Data S1.** PhosphoLink datasets, release V26.12.1. All datasets cover both phosphorylation and dephosphorylation.

**S1A.** Literature-derived regulatory evidence: evidence records extracted from the literature, including the original evidence sentences, the Annotation Score of each record, and the Relationship Evidence Score for each relationship.

**S1B.** Complete regulatory evidence: evidence records from the literature and the integrated external databases; Annotation Scores and Relationship Evidence Scores are given for literature-derived records only.

**S1C.** Protein entries: UniProt ID, name, regulatory role, family, and organism of each protein.

**S1D.** Kinase and phosphatase families: family type and member UniProt IDs.

**S1E.** Regulatory relationships: one row per relationship, with sites, supporting publications, and Relationship Evidence Scores.

**S1F.** Source literature: one row per publication, with PMID, year, title, and associated relationships.

**Supplementary Data S2.** Tau regulatory network, regulator autophosphorylation, and T217 evidence.

**S2A.** Tau regulatory network exported from the PhosphoLink website (three sheets: proteins, relationships, and literature).

**S2B.** The 120 Tau regulatory relationships, autophosphorylation of the 90 Tau-associated kinases, and Tau T217 isoform mapping with literature evidence (six sheets).

**Supplementary Data S3.** Reference relationships used for evaluation, with PMID, enzyme and substrate names and UniProt IDs, and sites.

**S3A.** Phosphorylation training set: 196 site-level records from 112 publications, revised from GPS 5.0.

**S3B.** Dephosphorylation training set: 93 relationships from 44 publications, revised from DEPOD.

**S3C.** Phosphorylation held-out validation set: 1,841 relationships from 1,961 publications.

**S3D.** Dephosphorylation held-out validation set: 636 relationships from 438 publications.

**S3E.** Independent test set, phosphorylation: 128 relationships from 200 publications; the 91 publications without an eligible relationship have empty enzyme and substrate fields.

**S3F.** Independent test set, dephosphorylation: 82 relationships from 200 publications, including 132 publications without an eligible relationship.
